# An evolutionarily conserved mechanism of gene-specific translation reinitiation controls EIN2 expression and ethylene sensitivity in plants

**DOI:** 10.64898/2026.12.22.774767

**Authors:** Anna N. Stepanova, Hao Chen, Ai-Te Kuo, Miguel A. Pérez-Amador, Beatriz Villar-Arcas, Lucía Gonzalo, Gemma Sans-Coll, Jorge Lozano-Juste, Takashi Hirayama, José M. Alonso, Catharina Merchante

## Abstract

Precise protein production is essential for plant development and adaptation. Translational regulation provides a rapid means of controlling protein synthesis, with upstream open reading frames (uORFs) acting as widespread *cis*-regulatory elements. After uORF translation, ribosomes can resume scanning and reinitiate through specialized machinery. The conserved MCTS1-DENR complex promotes post-termination ribosome recycling and supports translation reinitiation on selected short-uORF-containing transcripts in metazoans. Whether it plays a similar role in plants remained unknown. Here, we identify the Arabidopsis MCTS1 and DENR orthologues, EAD1 and EAD2, as components of a ribosome-associated complex required for efficient translation of specific uORF-containing mRNAs, including key ethylene and auxin signaling genes. Loss of EAD1 and EAD2 causes severe developmental defects, including infertility. Ribo-seq analyses reveal a preferential requirement for EAD1 in translating transcripts with active start–stop uORFs. Loss of *EAD1* causes ribosome accumulation upstream of stop codons, consistent with impaired post-termination recycling. Auxin attenuates the translational defects of *ead1* in uORF-containing mRNAs without substantially correcting ribosome accumulation at stop codons. Bypassing uORF-mediated translational control of *EIN2* restores ethylene responsiveness in *ead* mutants and enhances ethylene sensitivity in wild-type plants. Our findings link ribosome recycling and translation reinitiation to plant development and hormone responsiveness.

## INTRODUCTION

Precise regulation of gene expression is essential for plant growth, development, and adaptation to changing environmental conditions. This is achieved through coordinated control at multiple levels, including transcription, RNA processing and stability, translation, and protein turnover. Although transcript abundance is often used as a proxy for gene expression, mRNA levels do not necessarily correlate with protein accumulation, highlighting the importance of post-transcriptional mechanisms in determining protein output (Merchante, 2026). Translational regulation provides a dynamic means of controlling protein synthesis independently of transcript abundance, enabling plants to rapidly adjust the production of key regulatory proteins in response to developmental and environmental cues (Lyons et al., 2026).

In eukaryotes, translation comprises four stages: initiation, elongation, termination, and ribosome recycling. During initiation, the 40S ribosomal subunit associates with initiation factors and the initiator methionyl-tRNA to form the 43S pre-initiation complex. This complex is recruited to the mRNA 5‘end and scans the 5‘ leader (or 5‘untranslated region, 5’ UTR) until a start codon is recognized, triggering the joining of the 60S subunit to form an elongation-competent 80S ribosome. The ribosome then synthesizes the polypeptide until a stop codon is reached. Translation termination releases the nascent polypeptide and triggers ribosome recycling, during which the ribosomal subunits are separated and made available for further rounds of translation (reviewed in (Browning and Bailey-Serres, 2015; Lyons et al., 2026; Merchante et al., 2017).

Translation of individual mRNAs is regulated by *cis*-regulatory elements, such as upstream open reading frames (uORFs), short coding sequences located in the 5‘leader region. Approximately 30–60% of eukaryotic mRNAs contain at least one uORF (Sherlock et al., 2023). Their distribution is not random: uORFs are enriched in transcripts encoding regulatory proteins, such as transcription factors, signaling components, and protein kinases, and are less frequent in mRNAs encoding highly expressed housekeeping proteins, consistent with the emerging role of uORFs in gene expression regulation (Wethmar, 2014; Zhang et al., 2020). Depending on their features, including sequence, number, length, position, and initiation context, uORFs can have either positive or negative effects on downstream translation, although repression is more common (Dever et al., 2023; Von Arnim et al., 2014). Their effects also depend on cellular conditions and the availability or activity of translation initiation factors, allowing protein synthesis to respond to developmental and environmental signals (Dever et al., 2023; Gunišová et al., 2018; Lyons et al., 2026; Von Arnim et al., 2014; Wethmar, 2014). uORFs can repress downstream main ORF (mORF) translation through different mechanisms. In some cases, the encoded peptide induces ribosome stalling during elongation; in others, repression results from inefficient translation reinitiation, as ribosomes dissociate after uORF translation instead of resuming scanning and initiating translation at the mORF (Merchante et al., 2017).

Translation reinitiation requires that after encountering the stop codon of a uORF, the post-termination 40S subunit retains or reacquires the molecular components needed for a new round of initiation. In particular, retention of initiation factors on the ribosome during uORF translation, along with the time and distance available to reacquire other initiation components, determines whether a post-termination 40S subunit can reinitiate. Across eukaryotes, eukaryotic initiation factor 3 (eIF3) plays a key role in determining the fate of post-termination ribosomes by balancing ribosome recycling and translation reinitiation (Ahmed et al., 2018; Bohlen et al., 2020; Cuchalová et al., 2010; Lomakin et al., 2017; Roy et al., 2010; Schepetilnikov et al., 2013). Following initiation, eIF3 can remain transiently associated with the 40S subunit during uORF translation, promoting 40S retention on the mRNA and subsequent scanning after termination. Core and peripheral subunits, including eIF3a, eIF3c, and eIF3g, contribute to this process (Cuchalová et al., 2010; Jendruchová et al., 2024; Lomakin et al., 2017). In contrast, the accessory subunit eIF3j (Hcr1 in yeast) promotes mRNA eviction and 40S release, favoring ribosome recycling over reinitiation (Pisarev et al., 2007). Other initiation factors contribute to post-termination ribosome reconfiguration and reinitiation: eIF1 and eIF1A promote scanning and accurate start codon selection, while also contributing to the release of deacylated tRNA from post-termination 40S subunits; eIF2 delivers the initiator Met-tRNA_i_^Met^ required for a new round of initiation, and eIF4F promotes 5′-to-3′ scanning towards downstream initiation sites (Hellen, 2018; Skabkin et al., 2010).

In addition to canonical translation initiation and recycling factors, non-canonical factors have been implicated in the resolution of post-termination ribosomal complexes: the MCTS1–DENR heterodimer in metazoans and its yeast orthologs Tma20–Tma22 promote the release of deacylated tRNA from the P-site of post-termination 40S subunits, a step involved in ribosome recycling (Bohlen et al., 2020; Schleich et al., 2017, 2014; Young et al., 2021). In addition, MCTS1-DENR has also been implicated in the recruitment of initiation Met-tRNAiMet during translation reinitiation (Gunišová et al., 2018; Schleich et al., 2014; Skabkin et al., 2010). Consistent with this role, structural analyses suggest that DENR may functionally mimic eIF1 during reinitiation (Lomakin et al., 2017). However, the functional contributions of these factors to ribosome recycling and translation reinitiation appear to differ between organisms. In yeast, Tma20–Tma22 primarily promote 40S recycling, preventing aberrant translation in 3′ UTRs (Jendruchová et al., 2024; Young et al., 2021, 2018), whereas in metazoans MCTS1–DENR supports reinitiation downstream of specific short uORFs (Bohlen et al., 2020). The efficiency of this process depends on features of the uORF, including its length, start codon context, and, in some cases, the identity of its penultimate codon, which can influence the retention of deacylated tRNA in the post-termination complex (Bohlen et al., 2020; Castelo-Szekely et al., 2019; Jendruchová et al., 2024). Notably, MCTS1–DENR-dependent reinitiation has also been linked to the translation of genes involved in cell proliferation and oncogenesis (Bohlen et al., 2020).

In plants, uORFs play important roles in the regulation of metabolic homeostasis, development, and stress responses (Nazarian-Firouzabadi et al., 2026; Von Arnim et al., 2014; Zhang et al., 2020). For example, uORFs in the mRNAs encoding *VITAMIN C DEFECTIVE2* (*VTC2*), *S-ADENOSYLMETHIONINE DECARBOXYLASE1* (*AdoMetDC1*), or the transcription factor *bZIP11* mediate feedback regulation of the translation of their respective mRNAs in response to the availability of specific metabolites (ascorbate, polyamines, and sucrose, respectively (Hanfrey et al., 2005; Laing et al., 2015; Weiste et al., 2017). uORFs also contribute to pathogen responses through the regulation of *TBF1* translation (Xu et al., 2017a, 2017b) and to auxin-dependent development through the regulation of translation of auxin response factors (ARFs) (Nishimura et al., 2005; Rosado et al., 2012). However, knowledge of the molecular machinery underlying uORF-mediated translational regulation remains limited. The non-core eIF3 subunit eIF3h promotes reinitiation on specific uORF-containing mRNAs, including those encoding ARFs and bZIP transcription factors (Roy et al., 2010). More recently, FHIT (Fragile Histidine Triad), through its interaction with eIF3g, has been implicated in reinitiation and the translational regulation of CTR1, a key component of ethylene signaling (Zhang et al., 2024). In addition, several ribosomal proteins, including RPL24B/eL24y, RPL4D/uL4y, and RPL5A/uL18z, have been linked to the translation of specific uORF-containing mRNAs (Nishimura et al., 2005; Rosado et al., 2012). Reinitiation is also subject to hormonal regulation: auxin activates the ROP2–TOR–S6K1 pathway, leading to eIF3h phosphorylation and enhanced translation of uORF-containing mRNAs, including those encoding some *ARFs* and *bZIP11* (Schepetilnikov et al., 2017, 2013). A distinct form of reinitiation occurs during Cauliflower mosaic virus (CaMV) infection in Arabidopsis, where the plant-specific reinitiation-supporting protein RISP cooperates with the viral transactivator TAV, eIF3 and ribosomal proteins to promote reinitiation after translation of long viral ORFs (Mancera-Martínez et al., 2021; Thiébeauld et al., 2009). However, whether additional factors, such as the plant orthologues of MCTS1 and DENR, contribute to uORF-mediated translational regulation remains unknown.

Here, starting from the isolation of new ethylene- and auxin-defective (EAD) mutants, we identified and functionally characterized EAD1 and EAD2 as the Arabidopsis orthologs of MCTS1 and DENR, respectively. We show that EAD1 and EAD2 form a ribosome-associated heterodimeric complex required for the selective translation of specific uORF-containing mRNAs. Our findings support a role for EAD1–EAD2 in translation reinitiation and reveal a link between post-termination ribosome recycling and the regulation of hormone signaling in plants.

## RESULTS

### A conserved MCTS1–DENR complex is required for plant development

A forward genetic screen for ethylene-insensitive mutants identified two recessive complementation groups displaying similar developmental phenotypes. The mutants were isolated based on their weak ethylene insensitivity in the triple-response assay (Fig. 1A). This phenotype, although relatively mild, is comparable to that reported for *ein5* and stronger than that of *eil1*, two well-characterized ethylene signaling mutants (Merchante and Stepanova, 2017). Beyond ethylene insensitivity, both mutants showed severe pleiotropic developmental defects throughout the life cycle, including reduced rosette growth, loss of apical dominance, altered reproductive development, and sterility (Fig. 1B-F and Supplementary Fig. 1B-C). Although some flowers eventually acquired an almost wild-type morphology, homozygous mutants were completely infertile. Additional abnormalities, including short and asymmetric fruit valves, defective *pin*-like inflorescence structures, and incomplete cotyledon venation (Figs. 1D-G, Sup. Fig. 1C), suggested that developmental pathways regulated by auxin were also compromised, as these phenotypes are characteristic of auxin mutants defective in auxin efflux transport (*pin1*) (Gälweiler et al., 1998) or response (*pid, mp, ett*) (Bennett et al., 1995; Przemeck et al., 1996; Sessions et al., 1997). Heterozygous plants were phenotypically indistinguishable from wild type, indicating the recessive nature of both mutants. The mutants were designated *ethylene- and auxin-defective* (*ead*), *ead1* and *ead2*, reflecting the hormone-response phenotypes that led to their initial identification.

**FIGURE 1.**
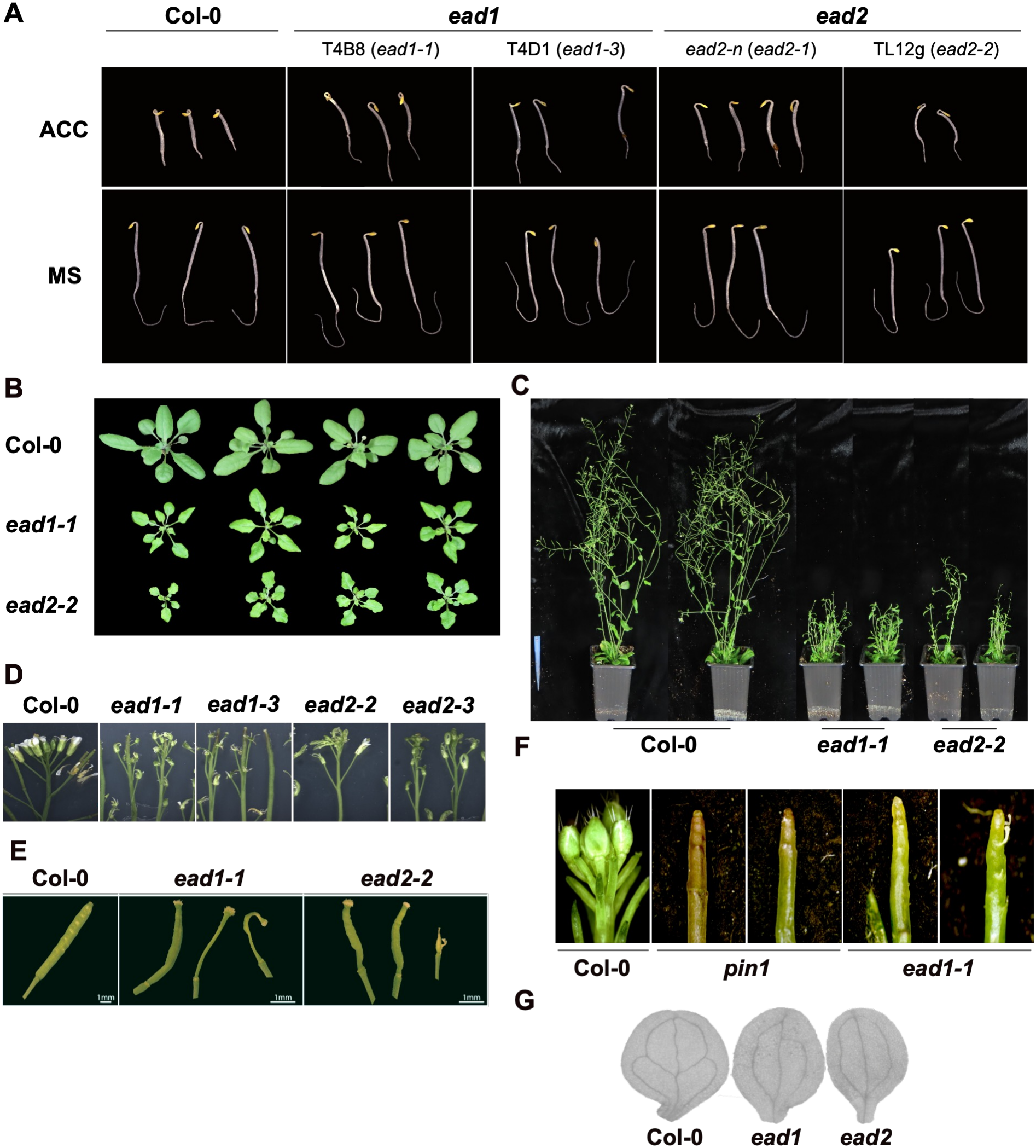
Loss of *EAD* function disrupts plant development. **A.** *ead* mutants show ethylene insensitivity in the triple response assay. Representative images of 3-day-old etiolated seedlings of the indicated genotypes grown in the presence of 10 µM ACC (top) and unsupplemented MS medium (bottom). **B-C.** *ead* mutants have smaller and paler rosettes and show loss of apical dominance. B. Representative rosettes of 4-week-old plants. C. 60-day-old plants of the indicated genotypes grown under long-day conditions **D-F.** *ead* mutants show abnormal flowers and gynoecia. Representative flowers (D) and gynoecia (E) of the indicated genotypes. F. Representative *pin*-like structures observed in *ead1*. **G.** *ead* mutants show incomplete venation. Representative cotyledon vascular patterns of the indicated genotypes.

Positional cloning identified the causal mutations underlying the phenotypes of *ead1* and *ead2* as residing in the genes *At1g09150* and *At5g11900*, respectively (Supplementary Fig. 2A). The identification of multiple independent alleles in each gene, all associated with the same phenotypes, further confirmed their causal identity (Supplementary Table 1). *EAD1* and *EAD2* encode the Arabidopsis orthologs of *MCTS1* and *DENR* in mammals (known as *Tma20* and *Tma22* in yeast), respectively, which function as evolutionarily conserved heterodimeric translation factors involved in ribosome recycling (Bohlen et al., 2020; Fleischer et al., 2006; Skabkin et al., 2010; Young et al., 2018). EAD1 is highly conserved, sharing 57% amino acid identity (75% similarity) with yeast Tma20 and 54% identity (75% similarity) with mammalian MCTS1. By comparison, EAD2 is more divergent, displaying 37% identity (54% similarity) with yeast Tma22 and 38% identity (57% similarity) with mammalian DENR (Supplementary Fig. 2B).

Structural studies have provided insights into the molecular basis of the activities of the MCTS1-DENR complex in recycling. DENR contains a C-terminal SUI1 domain structurally related to the canonical initiation factor eIF1, whereas MCTS1 contains a C-terminal PUA domain that contributes to its interaction with P-site tRNA (Ahmed et al., 2018; Lomakin et al., 2017; Reinert et al., 2006; Skabkin et al., 2010; Weisser et al., 2017). Together, these features support the ability of the complex to interact with the post-termination ribosome and facilitate tRNA release. Both EAD1 and EAD2 retain the characteristic domain organization of their counterparts. EAD1 contains the conserved PUA domain associated with RNA binding and translational regulation, whereas EAD2 harbors the characteristic SUI1 domain that forms the structural core of the eukaryotic translation initiation factor eIF1 (Supplementary Fig. 2B). Sequence alignment revealed that amino acid residues previously implicated in heterodimer formation, ribosome interaction, and tRNA binding (Ahmed et al., 2018; Lomakin et al., 2017; Weisser et al., 2017) are highly conserved in the Arabidopsis proteins (Supplementary Fig. 2B). Consistent with the conservation observed at the sequence level, AlphaFold modelling predicted that EAD1 adopts a fold highly similar to the solved crystal structure of human MCTS1 (Supplementary Fig. 2C). Structural information available for DENR is currently limited to its N- and C-terminal regions. Nevertheless, structural superposition revealed that the AlphaFold-predicted EAD2 model closely matches the experimentally determined structure of human DENR (Supplementary Fig. 2D).

Public transcriptomic datasets (ePlant (Waese et al., 2017), eFP Browser (Winter et al., 2007), Genevestigator (Hruz et al., 2008)) indicated that *EAD1* and *EAD2* are ubiquitously expressed throughout plant development, with the highest expression in rapidly dividing and proliferating tissues. No prominent changes in transcript abundance were observed across the developmental, hormonal, or stress conditions surveyed.

### EAD1 and EAD2 form a conserved ribosome-associated heterodimer

MCTS1-DENR in mammals and Tma20-Tma22 in yeast function as heterodimeric translation factors (Ahmed et al., 2018; Fleischer et al., 2006; Reinert et al., 2006). We therefore asked whether their Arabidopsis orthologs also form a conserved protein complex. Yeast two-hybrid assays revealed a direct interaction between EAD1 and EAD2 (Fig. 2A), which was independently confirmed by co-immunoprecipitation (Fig. 2B). This functional association was further supported genetically. *ead1 ead2* double mutants were phenotypically indistinguishable from either single mutant, whereas double heterozygotes were indistinguishable from wild-type plants (Fig. 2C-D), consistent with both proteins functioning as components of the same protein complex and their loss-of-function mutants being fully recessive.

**Figure 2.**
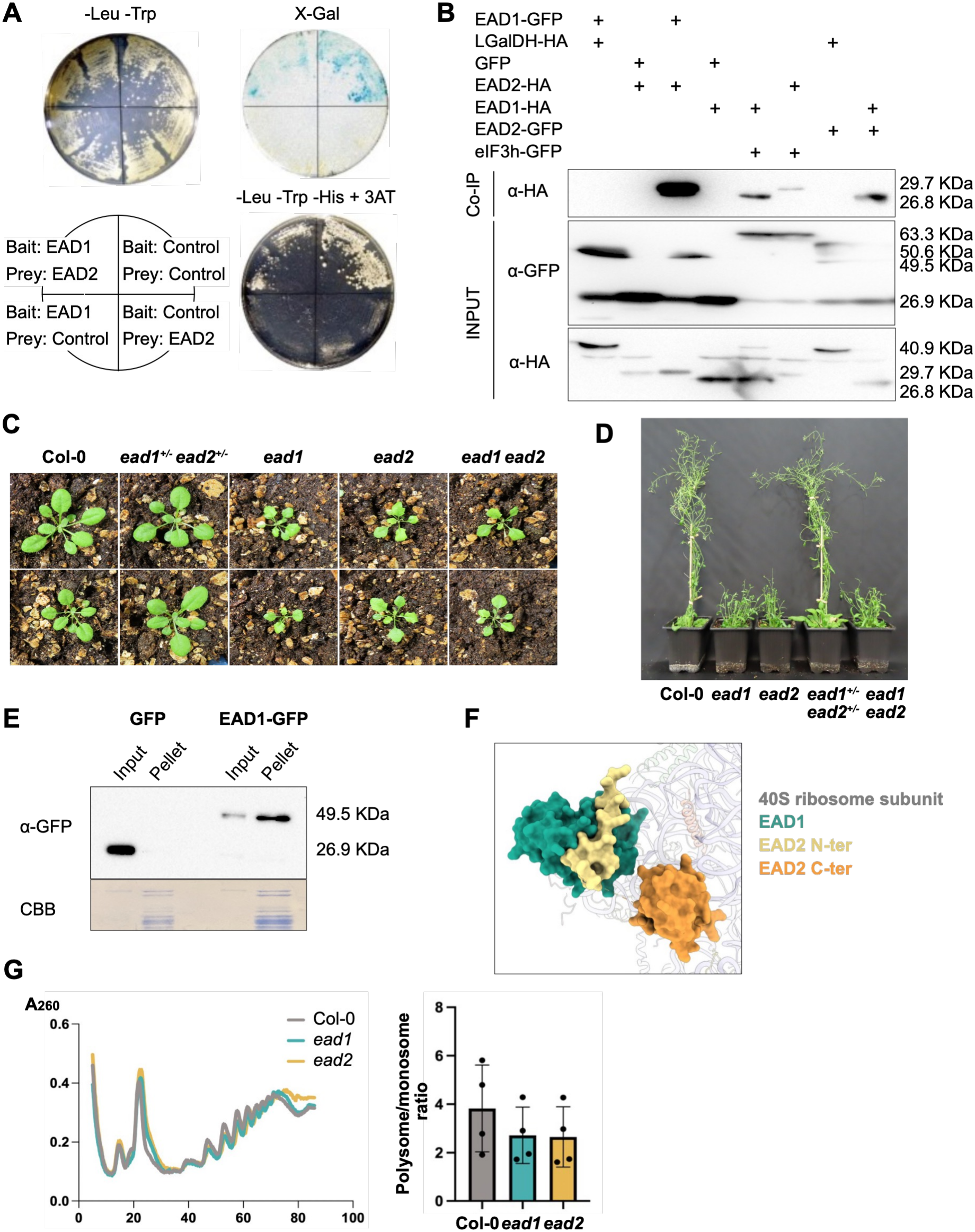
EAD1 and EAD2 heterodimerize, bind to translating ribosomes, and are not required for global translation. **A.** Yeast two-hybrid assay testing the interaction between EAD1 and EAD2. Growth on plasmid-selective media (-Leu-Trp, upper left), interaction-selective media lacking (-Leu-Trp-His +3AT, lower right), and activation of the *lacZ* reporter (upper right) are shown. Lower left, position of the corresponding bait and prey controls. **B.** Co-immunoprecipitation of EAD1, EAD2, and eIF3h. HA- and GFP-tagged proteins were transiently expressed in *N. benthamiana.* Proteins tagged with GFP were immunoprecipitated using GFP Trap beads. Co-immunoprecipitated proteins were detected by immunoblotting with anti-HA and anti-GFP antibodies. Free GFP and cytosolic LGalDH-HA were included as controls. **C-D.** Representative images of 25-day-old seedlings (C) and 60-day-old adult plants (D) of the indicated genotypes. The *ead* alleles shown here are *ead1-1* and *ead2-2.* **E.** Anti-GFP western blot of total proteins present in input and polysomal pellets from *N. benthamiana* expressing GFP or EAD1–GFP. Coomassie Brilliant Blue (CBB) staining is shown as a loading control. **F.** AlphaFold-predicted model of the interaction of EAD1 and EAD2 with the 40S ribosomal subunit, modeled over the crystal structure of MCTS1 and DENR bound to the 40S (PDB 5VYC). Within the complex, EAD1 had a mean pLDDT of 83.5, EAD2(C) of 73.3, and EAD2(N) of 71.3, whereas the central region remained at very low confidence (mean pLDDT 31.1). The modules in the dimer maintained the overlap with the human structures supporting the predictions: EAD1 with MCTS1 (PDB 3R90; RMSD 0.89-0.99 A), EAD2(N) with the N-terminal region of DENR bound to MCTS1 (PDB 6MS4; 0.91-0.98 A), and EAD2(C) with DENR in the ribosome-bound structure (PDB 5VYC; 1.83-1.92 A). **G.** Left: Polysome profiles of 14-day-old seedlings of the indicated genotypes. Absorbance at 260 nm was monitored across the sucrose gradient. Right: The polysome-to-monosome ratio was calculated for each sample and compared between each mutant and Col-0 using an unpaired two-tailed *t*-test. No significant differences were detected between Col-0 and *ead1* (*P* = 0.339) or *ead2* (*P* = 0.322).

To further characterize the Arabidopsis EAD complex, we determined the subcellular localization of the proteins. Transient expression of GFP-tagged EAD1 and EAD2 in *N. benthamiana* showed that both proteins localize predominantly to the cytoplasm, consistent with their proposed role in translation. Free GFP and eIF3h-GFP, as a cytosolic translation protein, were used as controls (Supplementary Fig. 3). EAD1 was also detected in the nucleus and nucleolus, revealing a broader subcellular distribution than anticipated (Supplementary Fig. 3A-B). The absence of free GFP in the nucleolus indicates that this is not due to potential cleavage of the fusion protein. Co-expression of EAD1-GFP and EAD2-mCherry confirmed that both proteins localize to the cytoplasm and the nucleus, but only EAD1-GFP is prevalent in the nucleolus (Supplementary Fig. 3C).

To determine whether the Arabidopsis EAD1 associates with translating ribosomes, EAD1-GFP was transiently expressed in *N. benthamiana*. Polysomes were isolated by ultracentrifugation through a sucrose cushion, and proteins associated with the polysomal pellet were analyzed by immunoblotting using an anti-GFP antibody. EAD1–GFP was consistently detected in polysome-enriched fractions, whereas free GFP was not recovered in the polysomal pellet (Fig. 2E), showing that EAD1 can associate with translating ribosomes, consistent with the reported ribosome association of the MCTS1–DENR and Tma20–Tma22 complexes.

Consistent with these experimental observations, AlphaFold modelling predicted that the Arabidopsis EAD1–EAD2 complex closely resembles the experimentally determined structure of the mammalian MCTS1–DENR complex bound to the 40S ribosomal subunit. Superposition of the predicted EAD1-EAD2 dimer onto the MCTS1-DENR-40S complex places the conserved basic surfaces of EAD1 and EAD2 at the expected contacts with 18S rRNA, supporting conservation of both the heterodimer interface, mediated by the N-terminal region of EAD2, and the mode of 40S binding (Fig. 2F).

### EAD1 promotes translation of uORF-containing transcripts

Given that EAD1 and EAD2 are orthologs of conserved translation factors, the severe developmental phenotypes of *ead* mutants raised the possibility that loss of EAD function broadly compromises protein synthesis. To determine whether global protein synthesis was affected in the *ead* mutants, we compared polysome profiles of wild-type and mutant seedlings. Despite their striking developmental defects, *ead* mutants displayed polysome profiles similar to those of wild-type plants, with no significant differences in the polysome-to-monosome ratio (Fig. 2G). These observations indicate that loss of EAD function does not substantially impair global translation.

Although the yeast Tma20–Tma22 and mammalian MCTS1–DENR heterodimers share a conserved role in resolving post-termination 40S complexes, their impact on overall protein synthesis diverges significantly across kingdoms. In *Saccharomyces cerevisiae*, deletion of TMA20 or TMA22 leads to widespread failure of 40S recycling, resulting in altered polysome profiles and aberrant non-canonical translation downstream of main coding sequences (Fleischer et al., 2006; Young et al., 2018). Conversely, depletion or knockout of DENR or MCTS1 in mammalian systems does not markedly alter global polysome profiles or the polysome-to-monosome ratio (Castelo-Szekely et al., 2019; Green et al., 2022), but instead selectively impairs translation reinitiation on a discrete subset of mRNAs carrying regulatory uORFs (Bohlen et al., 2023, 2020). Consistent with the metazoan model, our Arabidopsis *ead1* and *ead2* mutants exhibited severe developmental phenotypes despite displaying wild-type-like polysome profiles. We therefore asked whether the Arabidopsis EAD complex acts as a transcript-specific translational regulator of uORF-containing mRNAs, like its mammalian counterparts, rather than a global regulator of protein synthesis.

Given the pronounced auxin- and ethylene-related defects of the *ead* mutants, we searched for uORF-containing transcripts encoding components of these hormone-signaling pathways whose altered translation could account for the observed phenotypes. Among the candidates identified, we selected two key regulators: *MONOPTEROS (MP/ARF5),* an auxin signaling component, and *ETHYLENE INSENSITIVE2 (EIN2*), a central component of the ethylene signaling pathway, whose 5′ leaders contain eight and seven uORFs, respectively, as determined from their reference transcript sequences obtained from TAIR.

To determine whether EAD1 is required for translation of *MP/ARF5*, the native 5′ leader of *MP* was fused upstream of GFP and expressed from the constitutive *35S* promoter, thereby uncoupling translational regulation from transcriptional effects (Fig. 3A, top). The reporter was introduced into *ead1/+* plants, allowing wild-type and *ead1* siblings carrying the same transgene to be compared. Whereas wild-type seedlings accumulated abundant GFP, fluorescence and protein accumulation were strongly reduced in *ead1* (Fig. 3B-C). *GFP* transcript abundance could not explain this difference in protein accumulation (Fig. 3D), indicating a translational defect. To determine whether this dependence required the uORFs, we mutated all upstream AUG codons of the *MP* 5‘leader sequence to TTG codons without altering its overall length or predicted secondary structure (Fig. 3A, bottom). Removing the uORFs largely abolished the difference in GFP protein accumulation between WT and *ead1* seedlings, although GFP transcript abundance remained higher in the mutant (Fig. 3B, C, D).

**Figure 3.**
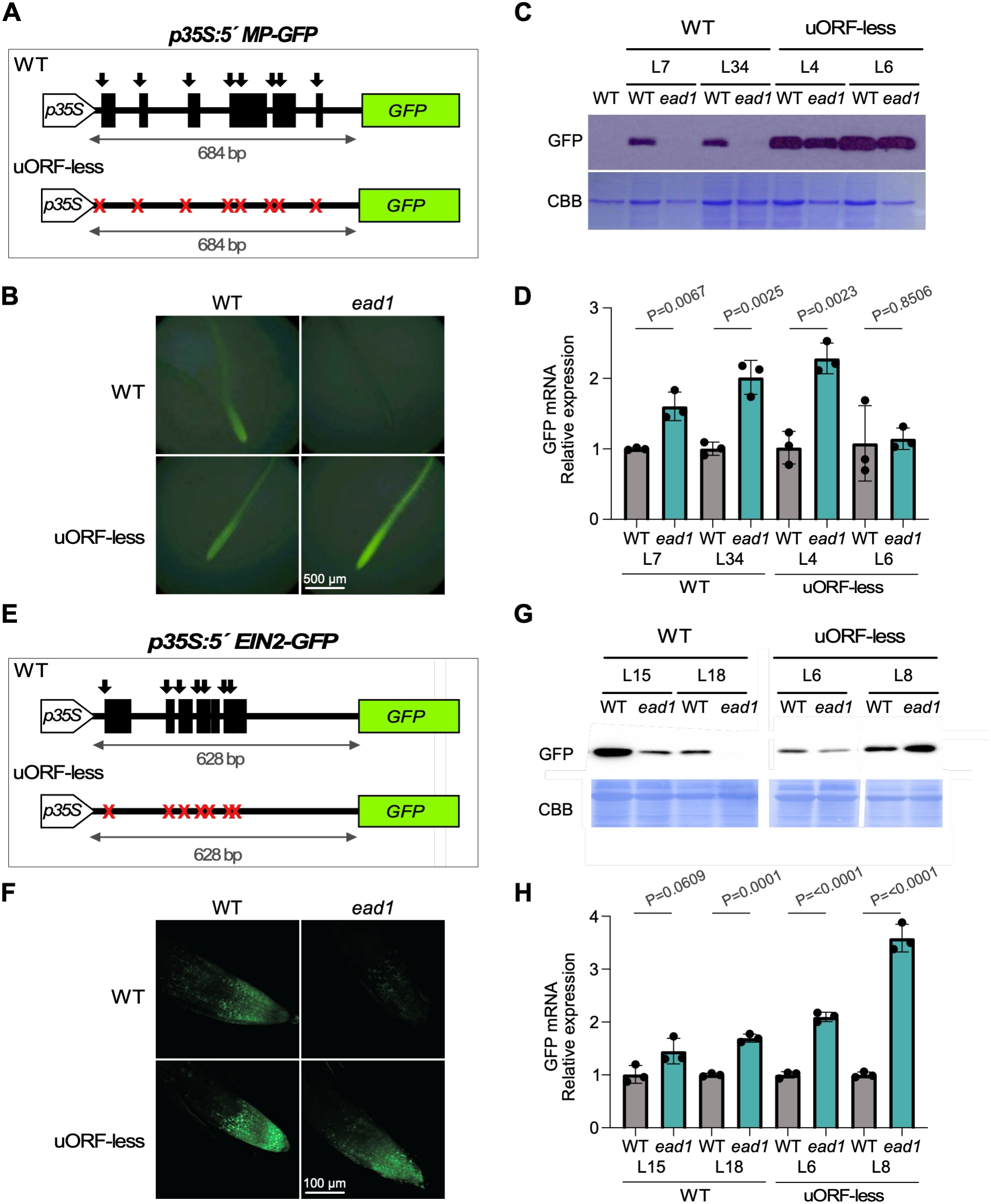
*EAD1* is required for efficient translation of the key hormone signaling genes *MP/ARF5* and *EIN2* A, **E.** Schematic representation of the *35Sp:5′UTR MP–GFP* (A) and *35Sp:5′ UTR EIN2–GFP* (E) reporter constructs. WT: the corresponding wild-type 5′ leader sequence was placed upstream of the GFP coding sequence under the control of the *35S* promoter. uORF-less: the corresponding uORF-less 5′ leader sequence was placed upstream of GFP. White boxes, black lines, black boxes, and green boxes represent the *35S* promoter, 5′ leader sequence, uORFs, and GFP coding sequence, respectively. Black arrows indicate the positions of uORF start codons (ATGs), and red crosses indicate ATGs mutated to TTGs in the uORF-less constructs. **B, F.** Representative fluorescence images of roots from 3-day-old, dark-grown WT and *ead1-1* seedlings expressing the *5‘MP-GFP* (B) or *the 5’EIN2-GFP* (D) reporter constructs. **C, G.** Anti-GFP western blot of total proteins from two selected WT and *ead1* transgenic lines for each reporter construct: *5‘MP-GFP* (C) and *5’EIN2-GFP* (G). Coomassie Brilliant Blue (CBB) staining is shown as a loading control. **D, H.** Relative expression of *GFP* mRNA from the lines shown in C and G. Bars represent means ± SEM for three biological replicates. Expression levels of the *GFP* transgenes were normalized against *At5g44200*. Statistical significance was determined using an unpaired, two-tailed Student’s t-test (P < 0.05). C, D, G, H: 10-day-old seedlings, germinated and grown in darkness for the first 3 days, and then moved to 16/8 light/dark cycle were used for protein and transcript analyses.

Following the same strategy (Fig. 3E), translation of *GFP* driven by the native *EIN2* leader was markedly reduced in *ead1*. Removal of the uORFs restored GFP protein accumulation to levels comparable to those in WT seedlings, although GFP transcript abundance remained higher in *ead1* (Fig. 3F, G, H), suggesting a uORF-mediated translational defect of *ead1* in reporter protein accumulation. Together, these results demonstrate that the uORFs in the *MP* and *EIN2* leaders confer EAD1 dependence on a downstream reporter.

Structural and biochemical studies in animals have shown that DENR–MCTS1 operates on post-termination 40S subunits that retain eIF3, preventing 40S dissociation and allowing scanning resumption (Bohlen et al., 2020; Lomakin et al., 2019, 2017). In Arabidopsis, eIF3h is required for reinitiation on regulatory uORFs (Roy et al., 2010). Given the functional similarities between EAD1–EAD2 and metazoan MCTS1–DENR, we investigated whether the plant complex could associate with eIF3h-containing complexes. Co-immunoprecipitation assays in *N. benthamiana* extracts showed that both EAD1 and EAD2 were recovered in association with eIF3h (Fig. 2B).

### Ribosome profiling indicates that EAD1 is required for the efficient translation of a specific subset of mRNAs

Our reporter assays showed that EAD1 is required for efficient translation of the uORF-containing leaders of MP and *EIN2* (Fig. 3). However, these experiments focused on two candidate transcripts involved in auxin and ethylene signaling, and the pleiotropic phenotypes of *ead* mutants suggested that additional EAD1-dependent mRNAs remained to be identified. Moreover, the largely unchanged polysome profiles of *ead* mutants (Fig. 2G) hinted that EAD1 and EAD2 do not broadly affect protein synthesis. We therefore performed ribosome profiling (Ribo-seq) and RNA-seq in two-week-old, light-grown wild-type and *ead1* seedlings to identify EAD1-dependent transcripts genome-wide and determine whether this dependence is associated with specific transcript features, particularly uORFs. Both genotypes were siblings from the segregating progeny of *ead1*^+/−^ plants carrying the *35S:MP-GFP WT* reporter described above (Fig. 3A, top). We selected this genetic background because we had already established the EAD1 dependence of this reporter (Fig. 3B–D), providing a known reference for interpreting the genome-wide translational changes detected by Ribo-seq.

The Ribo-seq libraries showed the expected characteristic features of ribosome footprints, including read lengths peaking at 28–29 nt, more than 97% of P-sites mapping to coding sequences, three-nucleotide periodicity, and high reproducibility between biological replicates (Supp Fig. 4A-C and Supplementary Table 2).

**Figure 4.**
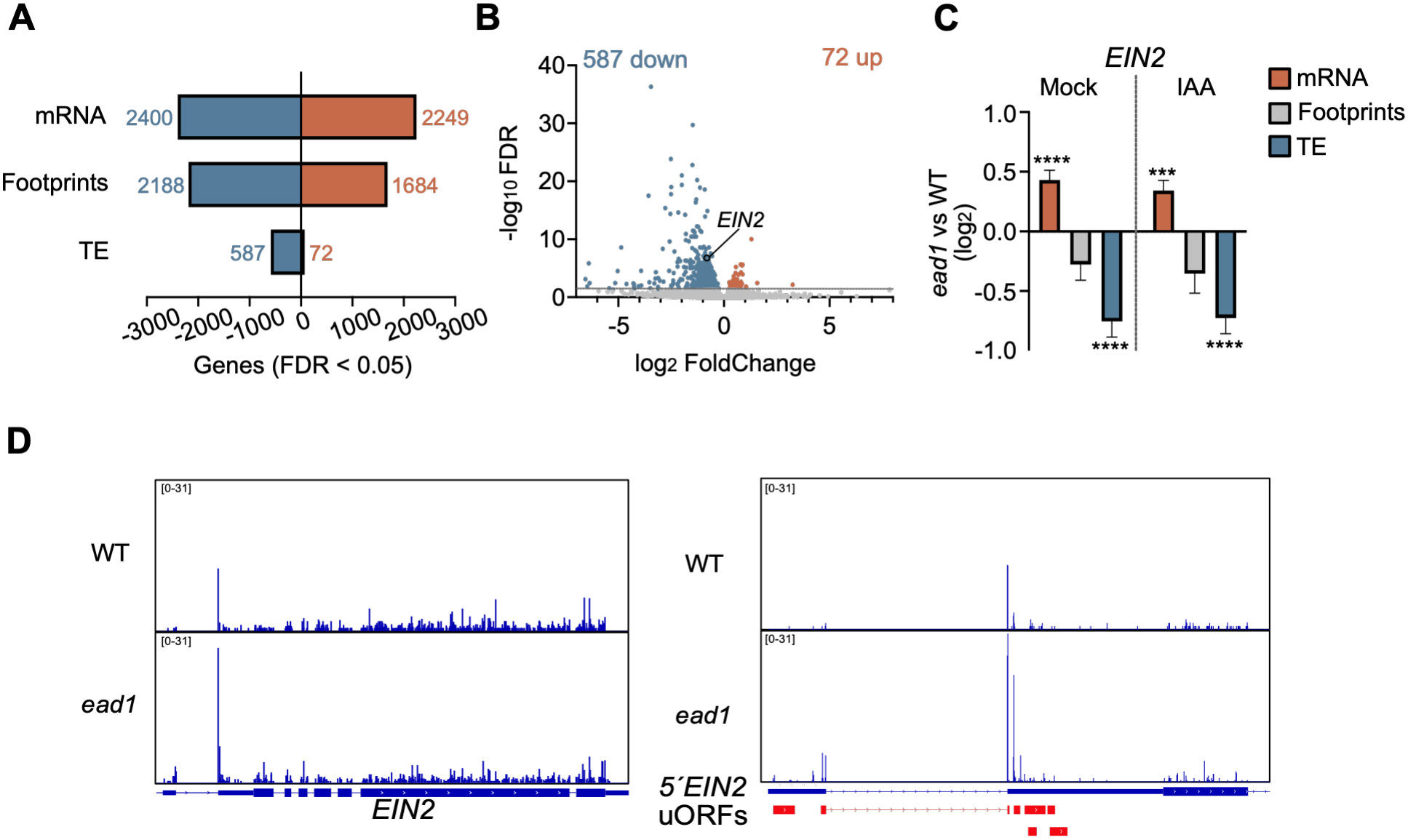
Loss of *EAD1* reduces the translation of a specific subset of mRNAs. A. Number of genes showing significantly increased (orange) or decreased (blue) mRNA levels, ribosome footprints, or translation efficiency (TE) in *ead1-1* relative to WT under mock conditions (DESeq2, FDR < 0.05). **B.** Volcano plot showing changes in TE in *ead1-1* relative to WT under mock conditions. Blue and orange dots indicate genes with significantly decreased and increased TE, respectively (FDR < 0.05, dashed line). *EIN2* is highlighted. **C.** Changes in *EIN2* mRNA abundance, ribosome footprint density, and TE in *ead1-1* relative to WT under mock and auxin-treated conditions (10 µM IAA, 4 h). Bars represent log_2_ fold changes and error bars indicate standard error; ns, FDR ≥ 0.05; *, FDR < 0.05; **, < 0.01; ***, < 0.001; ****, < 0.0001. **D.** Ribosome footprint P-site density coverage across the *EIN2* locus in WT and *ead1* seedlings grown under control conditions. Values represent the mean of two biological replicates after normalization with DESeq2 size factors. Tracks of the same type share the same scale, with ranges indicated in brackets. Left, entire gene (P-site counts summed and RNA coverage averaged in 10-nt bins). Right, enlarged view of the 5′ leader and the first 60 nt of the CDS (P-site counts in 3-nt bins). Blue, gene model; red, uORFs.

At the transcript level, *ead1* affected the abundance of 4,649 of the 20,532 tested genes (23%), with similar numbers of genes showing increased (2,249) or decreased (2,400) mRNA levels (FDR < 0.05; Fig. 4A, Supplementary Table 3). Up-regulated genes in *ead1* were enriched in GO terms related to responses to bacteria and fungi, regulation of responses to stimuli and stress, and cellular responses to hypoxia. Down-regulated genes were enriched in terms related to translation, photosynthesis, light harvesting, and the generation of precursor metabolites and energy (Supplementary Fig. 5, Supplementary Table 3). Given the severe developmental defects of *ead1*, these changes may reflect, at least in part, indirect consequences of EAD1 loss. In addition, the strong reduction in highly abundant photosynthesis-related transcripts may contribute to the apparent relative increase in other transcripts, reflecting changes in transcriptome composition.

In contrast, changes in translation efficiency (TE), calculated as the ratio of ribosome footprint abundance in coding sequences to mRNA abundance, were strongly biased towards reduced translation in *ead1*. Of the 659 genes showing significant changes in TE, 587 (89%) had reduced TE in *ead1*, whereas only 72 showed increased TE (Fig. 4A-B; Supplementary Table 4). Thus, EAD1 loss affected the TE in a relatively small subset of genes, consistent with the largely unchanged polysome profiles and supporting a specific rather than global role in translational regulation. Genes with reduced TE were enriched in protein kinases and developmental regulators (Supplementary Table 4), functional groups in which uORF-containing transcripts are over-represented (Von Arnim et al., 2014; Wethmar, 2014). This raised the possibility that uORFs contribute to the selective requirement for EAD1.

Consistent with our reporter assays (Fig. 3E-H), *EIN2* was among the genes with reduced TE in *ead1,* showing a 41% decrease (Fig. 4C). Footprint distribution along the transcript revealed that this reduction in coding-sequence footprints was accompanied by increased footprint density in the 5′ leader (Fig. 4D). Relative to the coding sequence, leader footprint density was threefold higher in *ead1* (P = 0.015), with the increase concentrated at uORF2 and uORF3 (2.6- and 4.3-fold, respectively; Fig. 4D). Thus, the endogenous EIN2 transcript shows the same EAD1-dependent translational behavior as the EIN2-GFP reporter, with evidence that individual uORFs are affected to different extents.

The TE of *MP* also decreased in *ead1*, although this difference was not statistically significant (Supplementary Fig. 6A). Because the Ribo-seq experiment used seedlings carrying the *35Sp:5′MP-GFP WT* reporter, reads mapping to the *MP* 5‘ leader could not be distinguished between the endogenous transcript and the transgene. We therefore calculated MP mRNA abundance and TE using only reads mapping to the endogenous coding sequence, which is absent from the reporter, and excluded leader-mapping reads, including those corresponding to uORFs, from the analysis.

### EAD1 is preferentially required for the translation of mRNAs containing translated start–stop uORFs

Since our Ribo-seq analysis showed that only a small subset of mRNAs had altered TE in *ead1*, we therefore asked whether their dependence on EAD1 was associated with specific transcript features. In metazoans, MCTS1–DENR preferentially supports translation reinitiation after short uORFs, particularly minimal start–stop uORFs, in which the AUG start codon is immediately followed by a stop codon (Bohlen et al., 2020; Meurs et al., 2024; Schleich et al., 2017, 2014). Because standard uORF annotations often exclude such short elements, we searched for all AUG-initiated uORFs in the 5′ leaders of Arabidopsis transcripts, regardless of their length. We then used ribosome footprints in the WT libraries to identify which uORFs were translated. This analysis identified 41,131 uORFs in 12,744 genes, including 2,826 start–stop uORFs in 2,391 genes.

We then grouped genes according to the shortest translated uORF in their 5′ leader and compared their TE changes in *ead1* with those of genes lacking uORFs (Fig. 5A, B). Genes containing only untranslated uORFs showed little change in TE. By contrast, genes with translated uORFs showed greater TE reductions in *ead1*, particularly when their shortest translated uORF was shorter than 30 codons. The strongest effect was observed for genes containing start–stop uORFs: 45% (25 of 56) showed significantly reduced TE, compared with 1.4% of genes without uORFs and 3–15% of genes whose shortest translated uORF was longer (Fig. 5A, B; Supplementary Table 5). Thus, EAD1 preferentially supports the translation of mRNAs containing short translated uORFs, with the strongest dependence observed for start–stop uORFs, resembling the preference reported for metazoan MCTS1–DENR.

**Figure 5.**
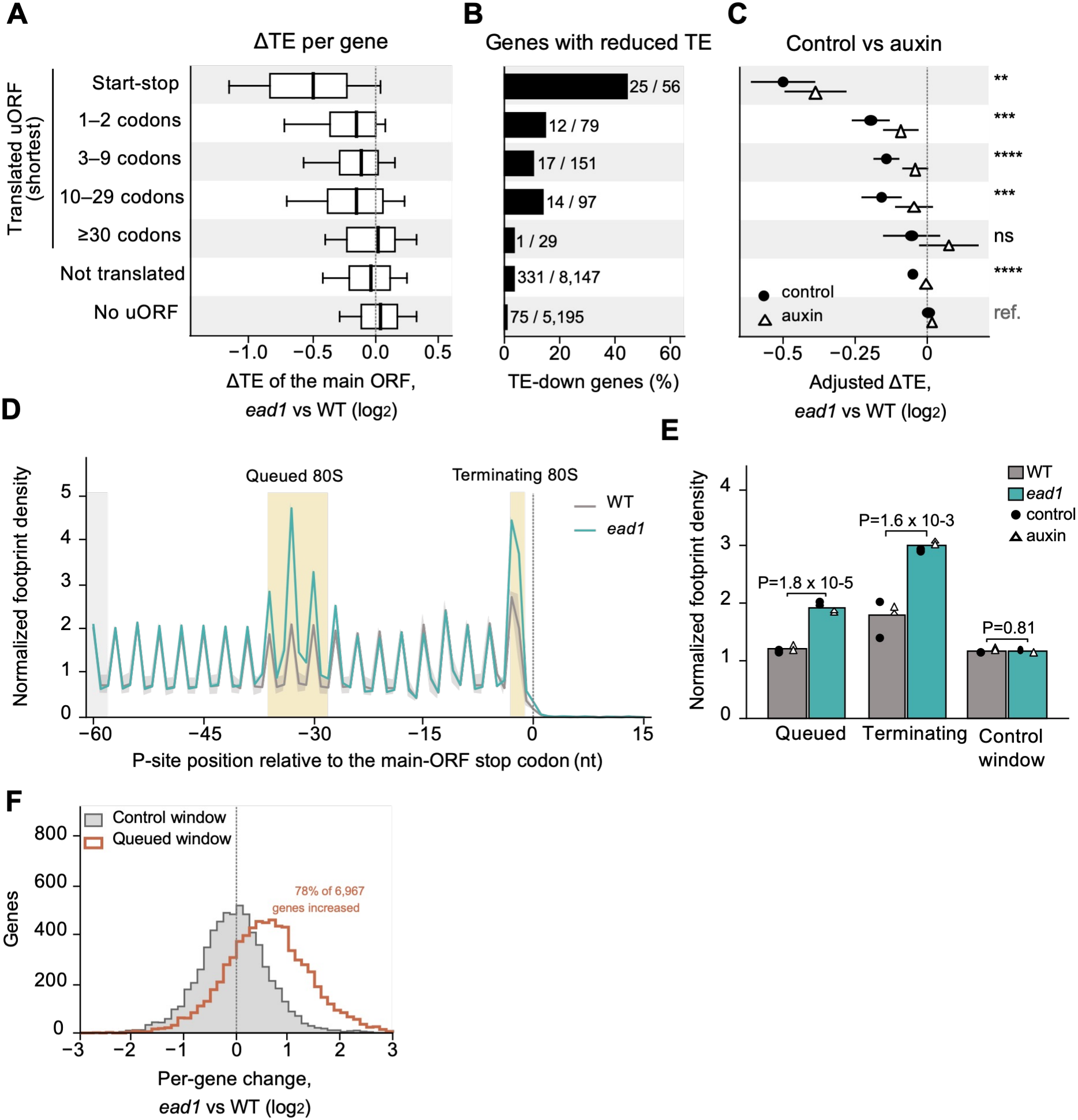
EAD1 is preferentially required for the translation of mRNAs with translated start–stop uORFs, and its loss causes ribosome queuing upstream of stop codons. A. Distribution of changes in main ORF TE in *ead1-1* relative to WT for genes classified according to their shortest translated uORF: start–stop, 1–2, 3–9, 10–29 or ≥30 codons between the AUG and stop codons. Genes with untranslated uORFs and genes without uORFs are shown separately. A uORF was considered translated when at least five P-sites from the pooled WT mock libraries mapped to its AUG. Boxes represent the interquartile range, thick lines the median, and whiskers the 10th–90th percentiles. **B.** Percentage of genes showing significantly reduced TE in ead1 (FDR < 0.05) in each of the gene classes shown in A. Numbers indicate the number of genes with reduced TE over the total number of genes in each class. **C.** Adjusted mean changes in TE for each gene class under mock (circles) and auxin-treated (triangles) conditions. Values were adjusted for mRNA abundance, 5′ leader length, and CDS length using weighted least squares. Lines indicate 95% confidence intervals. Asterisks indicate significant class × treatment interactions relative to genes without uORFs. The interaction was significant for all uORF-containing classes except those with a shortest translated uORF longer than 30 codons (P = 0.08). Significance levels: ns, P ≥ 0.05; *, P < 0.05; **, P < 0.01; ***, P < 0.001; ****, P < 0.0001. Gene classes are arranged in the same order in A–C **D.** Ribosome P-site density around the stop codon of the main ORF at single-nucleotide resolution, normalized to CDS density and averaged over 12,753 genes in mock-treated seedlings. Lines represent the mean of two biological replicates and shading indicates the range. Yellow regions indicate the P-site positions of terminating ribosomes (−3 to −1 nt) and queued ribosomes (−36 to −28 nt). The grey region marks the control window used in E. **E.** Normalized P-site density in the queued, terminating and control (−66 to −58 nt) windows in individual libraries. Circles and triangles indicate control and auxin-treated (10 µM IAA, 4 h) samples, respectively; bars represent the mean of four libraries per genotype. P values indicate the genotype effect in a linear model of log₂-transformed densities including treatment. **F.** Distribution of per-gene changes in P-site density (log₂ ead1/WT) in the queued window (outline; 6,967 genes) and the control window (grey; 6,203 genes). Values were calculated from four libraries (two biological replicates each under mock and auxin treatment) pooled per genotype. Only genes with at least 20 P-sites in the corresponding window were included.

### Loss of *EAD1* causes the accumulation of ribosomes one footprint upstream of stop codons

In humans and yeast, the MCTS1–DENR and Tma20–Tma22 complexes promote the recycling of post-termination 40S subunits (Bohlen et al., 2023, 2020; Young et al., 2018). In their absence, unrecycled 40S subunits remain stalled at stop codons and act as barriers to trailing 80S ribosomes. Although conventional Ribo-seq does not capture these 40S subunits, their presence can be inferred from the accumulation of 80S footprints approximately 30 nt upstream of stop codons, corresponding to ribosomes queued behind them. This signature has been confirmed directly by 40S ribosome profiling in yeast and mammalian cells (Bohlen et al., 2023, 2020; Young et al., 2021).

Given the sequence and structural conservation of EAD1–EAD2 and its role in the translation of uORF-containing mRNAs, we asked whether EAD1 also contributes to post-termination 40S recycling. If so, its loss would be expected to produce a similar pattern of ribosome accumulation upstream of stop codons. We therefore analyzed P-site distributions around the main ORF stop codons in 12,753 genes with high Ribo-seq coverage. In WT seedlings, footprint density showed the expected three-nucleotide periodicity and a peak corresponding to terminating ribosomes, whose P-site occupies the last sense codon (Fig. 5D). In *ead1*, we observed increased footprint density both at the stop codon and approximately 30 nt upstream. The latter increase was concentrated in the window spanning codons −12 to −10, where footprint density was 1.6-fold higher than in WT, with a maximum at codon −11 (Fig. 5D and E). This position corresponds to one footprint length upstream of the terminating ribosome.

This accumulation was reproducible across all ead1 libraries (Fig. 5E) and was not restricted to a small subset of genes: 78% of the 6,967 genes with high coverage showed increased footprint density in the −11 codon window. By contrast, no increase was detected in the control window (codons −22 to −20; Fig. 5E,F). Together, these results suggest that loss of EAD1 delays the resolution of post-termination complexes, leading to the accumulation of trailing 80S ribosomes one footprint upstream of stop codons.

### Auxin partially attenuates the translational defects of *ead1* without substantially relieving ribosome queuing at stop codons

Auxin is a major regulator of plant development and can promote translation reinitiation through TOR-dependent phosphorylation of eIF3h (Schepetilnikov et al., 2013). Given that EAD1 is required for the efficient translation of a subset of uORF-containing mRNAs, including genes involved in auxin signaling, we asked whether auxin affects the translational defects observed in *ead1*. For this, two-week-old, light-grown wild-type and *ead1* seedlings were treated with 10 μM IAA or the corresponding mock solution for 4 h before harvesting. The parallel mock-treated samples are described above.

In auxin-treated seedlings, the effect of *ead1* on TE was also predominantly negative: 284 genes showed reduced TE, compared with only 63 showing increased TE (Supplementary Table 6). Nevertheless, the overall effect of *ead1* on TE was significantly weaker following auxin treatment. Only eight individual genes showed a significant genotype × treatment interaction (FDR < 0.05), all with a weaker TE defect under auxin. However, when considering all well-expressed genes, the aggregate effect of the mutation was attenuated by 26% compared with mock conditions. (Supplementary Table 6).

We next asked whether auxin affected different classes of uORF-containing genes in the same way. To do this, we compared TE changes across the gene classes defined in Fig. 5A. Genes without uORFs were essentially unaffected by *ead1* under either condition (Fig. 5C). In contrast, the reduction in TE caused by *ead1* was smaller under auxin treatment in all classes of uORF-containing genes. This attenuation was significantly stronger than in genes without uORFs for all classes except those with a shortest translated uORF longer than 30 codons (Fig. 5C). Despite this attenuation, genes containing translated start–stop uORFs remained the most strongly affected class under auxin treatment (Fig. 5C). Thus, auxin partially alleviates the translational defects associated with *ead1*, but does not eliminate the particularly strong dependence of start–stop uORF-containing transcripts on EAD1.

Importantly, the attenuation of TE defects was not accompanied by a comparable reduction in ribosome accumulation at stop codons. The terminating-ribosome peak increased to a similar extent in *ead1* under mock and auxin conditions, whereas the queued-ribosome peak was only slightly reduced by auxin relative to the upstream control window (Fig. 5E). This change was much smaller than the attenuation of the TE defects. Thus, auxin partially alleviates the translational defects associated with *ead1* without substantially correcting the underlying post-termination defect.

We also examined how auxin affected the translation of individual EAD1 targets. Under mock conditions, *MP* TE was lower in *ead1* than in WT, although the difference was not statistically significant (Supplementary Fig. 6A). Following auxin treatment, this reduction was statistically significant (Supplementary Fig. 6A and Supplementary Tables 4 and 6). By contrast, *EIN2* TE was reduced to a similar extent in *ead1* under mock and auxin conditions (Fig. 4C). Thus, the translational response to auxin differed between these two EAD1 targets: whereas the reduction in MP TE reached significance only under auxin treatment, EIN2 remained similarly dependent on EAD1 under both conditions. These results suggest that auxin does not uniformly compensate for the loss of EAD1, but rather modulates its translational effects in a transcript-dependent manner.

### EAD-dependent translation of EIN2 may underlie *ead* mutants’ ethylene defects

The defective translation of the *EIN2* 5‘ leader-containing reporter suggested that impaired expression of this central signaling component could explain the ethylene-insensitive phenotype of *ead* mutants. To test this hypothesis, we employed recombineering to generate two genomic *EIN2* constructs for the complementation of ethylene insensitivity of *ead* mutants. One contained the native genomic *EIN2* locus harboring its own promoter, 5‘ leader, exons, introns, 3’UTR and terminator (Fig 6A, top). The parallel construct, also generated by recombineering, contained an equivalent genomic clone in which all upstream AUG codons in the 5′ leader, except for the first, were mutated to TTGs. The first AUG, located close to the transcription start site, was retained because it is poorly translated in our Ribo-seq data. This modification was designed to bypass EAD-mediated translational regulation while preserving the endogenous promoter, introns, and other regulatory sequences (Fig 6A, bottom).

**Figure 6.**
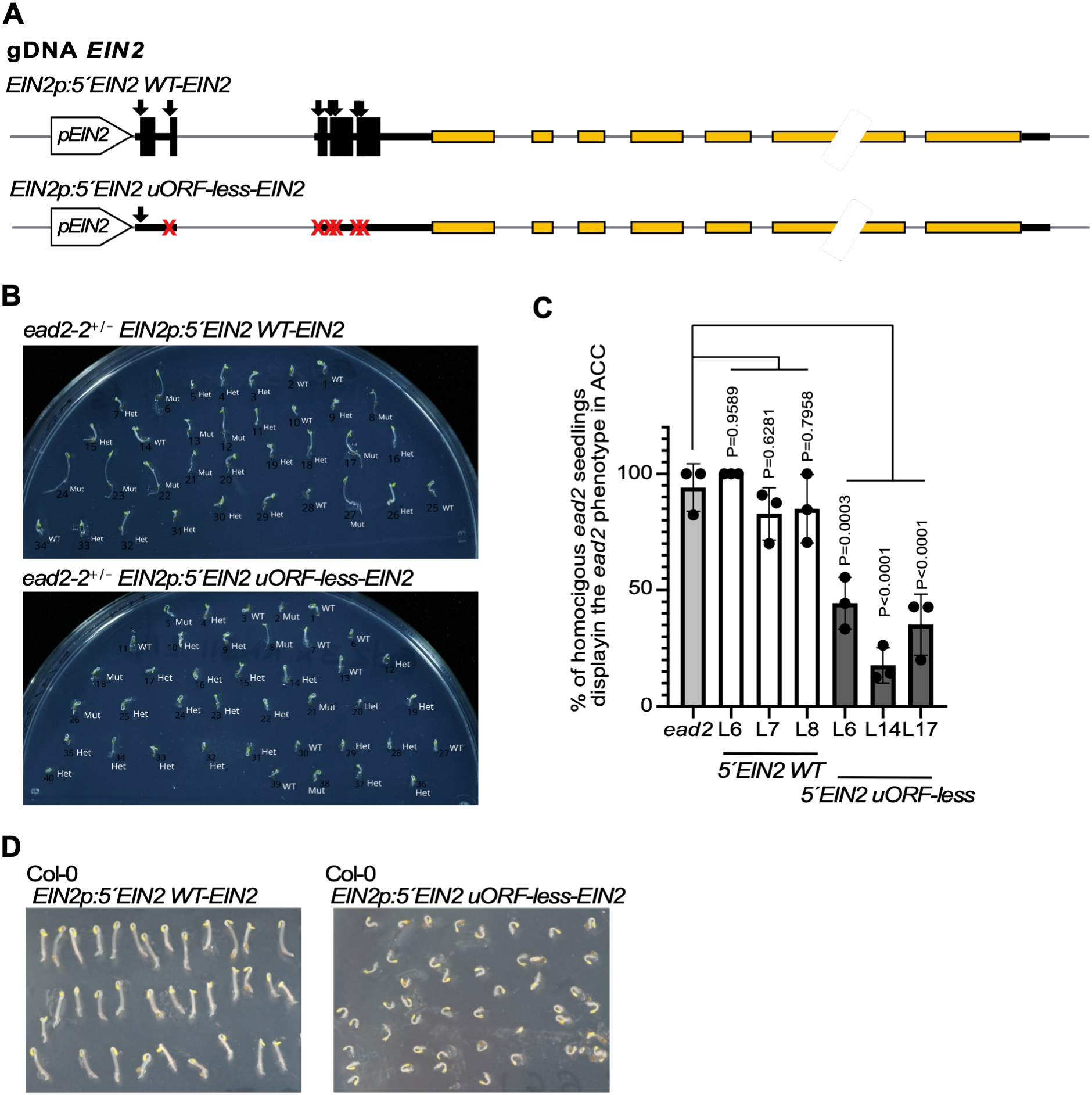
uORF-dependent translation of *EIN2* mediates ethylene responsiveness A. Schematic representation of the genomic *EIN2* recombineering constructs used in this study. Grey line indicates the EIN2 genomic locus and introns. The *EIN2* native promoter is represented (not to scale). Thick black lines represent the 5′ and 3′ untranslated regions (UTRs), black boxes indicate the uORFs, and yellow boxes represent EIN2 exons. The 6^th^ long exon has been interrupted for space reasons. Black arrows indicate the positions of the uORF start codons (ATGs) in the *EIN2p:5‘UTR EIN2-EIN2* WT construct. Red crosses indicate ATGs mutated to TTGs in the *EIN2p:5’UTR EIN2 uORF-less-EIN2* construct. **B.** Representative images of the segregant population of *ead2-2^+/-^* 3-day-old seedlings expressing the constructs represented in A and grown in 10 µM ACC. **C.** Percentage of *ead2-2* plants transformed with the constructs represented in A displaying an *ead2* phenotype in a triple response assay. Three independent transgenic lines per construct were tested. Statistical significance was assessed by ordinary one-way ANOVA followed by Dunnett’s multiple-comparisons test, using *ead2-2* as the control. B-C. *ead2-2* allele was employed in the complementation experiments. **D.** Representative images of 3-day-old etiolated Col-0 seedlings expressing the constructs represented in A and grown in 10 µM ACC.

Because we performed recombineering in a JATY bacterial artificial chromosome carrying a Basta resistance gene, we chose *ead2-2* for this EAD mutant complementation experiment, which lacks Basta resistance (whereas both *ead1* T-DNA alleles are already resistant to the herbicide). Introduction of the wild-type *EIN2* genomic clone into *ead2-2* plants failed to rescue the ethylene-insensitive phenotype of the mutant (Fig. 6B, C). In contrast, expression of the uORF-less genomic construct restored wild-type ethylene responses in more than 60% of independent transformants and exceeded 85% rescue in one transgenic line (Fig. 6B, C). These results demonstrate that bypassing uORF-mediated translational control of *EIN2* is sufficient to overcome the ethylene signaling defect caused by loss of *EAD* activity. If our interpretation is correct, enhanced translation of *EIN2* in the uORF-less construct should also alter ethylene responses in the wild-type background. Consistent with this prediction, transgenic seedlings expressing the wild-type *EIN2* genomic construct were phenotypically indistinguishable from untransformed controls, whereas plants expressing the uORF-less version became strongly hypersensitive to ethylene (Fig. 6D). Thus, translational regulation of *EIN2* is not only required for normal levels of ethylene signaling but also contributes to the quantitative control of ethylene responsiveness.

Together, these results highlight the importance of uORF-mediated translational regulation of gene expression for proper plant development and hormone signaling.

## DISCUSSION

Translation reinitiation following the translation of uORFs is an important mechanism for regulating gene expression in eukaryotes. Although several components of the plant translation reinitiation machinery have been identified, the contribution of the conserved MCTS1–DENR complex to this process has remained unexplored. Here, we identify and functionally characterize EAD1 and EAD2 as the plant orthologues of MCTS1 and DENR, respectively, and demonstrate that they form a ribosome-associated heterodimer required for the efficient translation of specific uORF-containing mRNAs, including key regulators of auxin and ethylene signaling. We further show that auxin modulates the translational consequences of EAD1 loss, selectively attenuating defects in the translation of uORF-containing mRNAs without correcting the associated ribosome accumulation at stop codons. Finally, we establish the physiological relevance of uORF-mediated translational control of EIN2: bypassing its uORFs restores ethylene responsiveness in *ead* mutants and enhances ethylene sensitivity in wild-type plants. Together, these findings uncover a link between ribosome recycling and translation reinitiation that connects hormonal regulation of translation with plant development and hormone responsiveness.

### EAD1–EAD2 define a conserved translation regulatory complex in plants

The identification of EAD1 and EAD2 as the Arabidopsis orthologues of MCTS1 and DENR, respectively, reveals the evolutionary conservation of this translation regulatory machinery in plants. Both proteins retain the characteristic domains of their metazoan and yeast counterparts, including the PUA domain in EAD1 and the SUI1 domain in EAD2, as well as residues implicated in heterodimer formation and ribosome interaction. Structural modelling further supports this conservation, revealing highly similar folds between Arabidopsis EAD1 and human MCTS1, and between EAD2 and human DENR. Consistent with these findings, we demonstrated that EAD1 and EAD2 physically interact, while EAD1 associates with polysome-enriched fractions, supporting a conserved ribosome-associated function of the complex.

Despite the severe developmental defects of *ead1* and *ead2* mutants, their polysome profiles remain largely unaffected, indicating that loss of *EAD* activity does not substantially compromise bulk protein synthesis. This contrasts with the widespread defects in ribosome recycling and translation reported in yeast mutants lacking *Tma20* or *Tma22* (Young et al., 2021, 2018), but resembles the selective translational defects described in metazoan cells depleted of *MCTS1* or *DENR* (Castelo-Szekely et al., 2019; Meurs et al., 2024). Indeed, loss of EAD1 or EAD2 preferentially affects the translation of specific uORF-containing transcripts, placing plants functionally closer to metazoans, where MCTS1–DENR promotes productive reinitiation on selected mRNAs. The molecular basis underlying these functional differences across eukaryotic lineages remains unclear.

In metazoans, MCTS1–DENR promotes the release of deacylated tRNA from the P site of post-termination 40S subunits, facilitating the resumption of scanning and downstream translation initiation (Bohlen et al., 2020; Lomakin et al., 2017; Weisser et al., 2017). The conserved domains and residues in EAD1 and EAD2 suggest that plant proteins may retain similar capacities for ribosome and tRNA interactions, although these have not yet been demonstrated directly. A potential link with the plant reinitiation machinery is further suggested by our finding that both EAD1 and EAD2 co-immunoprecipitate with eIF3h, an established regulator of uORF-dependent reinitiation in Arabidopsis (Roy et al., 2010). In metazoans, eIF3 can remain associated with the 40S subunit during the translation of short uORFs, preventing its dissociation from the mRNA after termination and favoring subsequent scanning (Mohammad et al., 2017). In this context, MCTS1–DENR-mediated release of the deacylated tRNA from the post-termination 40S subunit can promote translation reinitiation rather than ribosome dissociation (Bohlen et al., 2020; Jendruchová et al., 2024; Lomakin et al., 2017). Our finding that both EAD1 and EAD2 are recovered in eIF3h-containing complexes raises the possibility that the plant proteins operate in a similar context, potentially coupling post-termination tRNA release with the retention of the 40S subunit on the mRNA for reinitiation. However, whether EAD1–EAD2 and eIF3h functionally cooperate during translation reinitiation, and whether such a mechanism operates in plants, remains to be established.

A related factor, eIF2D (Ligatin), combines functional domains related to those of MCTS1 and DENR within a single polypeptide and partially overlaps with their functions in yeast and mammals (Meurs et al., 2025; Skabkin et al., 2010; Young et al., 2021). Arabidopsis *eif2d* mutants did not display any detectable developmental or ethylene-response phenotypes in our hands under the conditions examined. Although this does not exclude more specific or condition-dependent functions, it suggests that EAD1–EAD2 is the predominant module involved in the developmental and hormonal processes investigated here. This is consistent with recent studies in mammalian cells showing that MCTS1–DENR is the primary factor supporting reinitiation on uORF-containing transcripts, whereas eIF2D plays a more limited or context-dependent role in this process—such as compensating in the absence of MCTS1–DENR or acting during stress-related conditions—with its main physiological functions likely lying outside uORF reinitiation (Bohlen et al., 2020; Meurs et al., 2025).

### EAD1 promotes the translation of a specific subset of mRNAs, preferentially those containing start–stop uORFs

The severe developmental and hormone-response phenotypes of *ead* mutants, despite largely unaffected global translation, suggested that EAD1–EAD2 regulates specific transcripts rather than bulk protein synthesis. Our reporter assays identified MP/ARF5 and EIN2, key regulators of auxin and ethylene signaling, as EAD1-dependent targets and demonstrated that this dependence is conferred by their uORFs. Genome-wide ribosome profiling further supported a selective role for EAD1 in translation, with reduced TE affecting only a small fraction of genes and *EIN2* among the affected transcripts. Together, these findings establish EAD1–EAD2 as regulators of uORF-dependent translation in plants. However, since not all uORF-containing transcripts necessarily depend on EAD1-EAD2 activity, an important question is which features determine this selectivity. The strongest association was with the presence of a translated start–stop uORF, with *EAD1* dependence progressively decreasing as the shortest translated uORF increased in length. This preference resembles that reported for MCTS1–DENR in *Drosophila* and human cells (Bohlen et al., 2020; Schleich et al., 2017, 2014), and is consistent with *in vitro* evidence that *DENR* dependence during reinitiation is modulated by uORF length (Meurs et al., 2025). Its conservation in plants suggests that preferential support of translation downstream of very short uORFs is a shared functional feature of these proteins.

One possible explanation for the preferential requirement for EAD1–EAD2 at start–stop uORFs relates to the identity of the deacylated tRNA remaining in the P site after uORF termination. In these uORFs, termination occurs immediately after initiation, leaving the initiator tRNA in the P site of the post-termination 40S subunit. In metazoans, the identity of this tRNA, which is determined by the last sense codon of the uORF, influences the requirement for MCTS1–DENR (Bohlen et al., 2020). The deacylated initiator tRNA may therefore be particularly dependent on EAD1–EAD2 for its release. However, not all transcripts containing translated start–stop uORFs depend on EAD1, suggesting that additional features, including uORF sequence context, position within the 5′ leader, or the presence of other uORFs, contribute to this selectivity.

An additional link between EAD1–EAD2 and the plant reinitiation machinery emerged from our co-immunoprecipitation experiments, which showed that both EAD1 and EAD2 were recovered in eIF3h-containing complexes. Although these experiments do not establish a direct interaction, this association is consistent with the proposed role of eIF3 in post-termination reinitiation.

### Ribosome queuing at stop codons suggests that EAD1 promotes the timely release of post-termination 40S subunits

Our ribosome profiling revealed an accumulation of 80S ribosomes one footprint upstream of main ORF stop codons in *ead1*, resembling the queuing signature observed in yeast *tma20* and *tma22* mutants. In yeast, this accumulation results from trailing ribosomes queuing behind post-termination 40S subunits that fail to be recycled, as directly demonstrated by 40S profiling (Young et al., 2021, 2018). Similarly, loss of DENR in human cells leads to the accumulation of 40S recycling intermediates at stop codons (Bohlen et al., 2020). Our results therefore suggest that, as in yeast and metazoans, EAD1 promotes the timely release of post-termination 40S subunits in plants, a step that, according to the metazoan model, involves removal of the deacylated tRNA from the P site. However, unlike yeast *tma20* and *tma22* mutants, *ead1* showed only a modest increase in footprints within 3′ UTRs (1.1-fold), suggesting that in plants retained 40S subunits rarely engage in aberrant reinitiation downstream of the main ORF.

An interesting distinction is that ribosome queuing was detected around the stop codons of most genes, whereas reduced TE affected only a subset of transcripts, predominantly those containing uORFs. This difference may reflect when EAD1 activity is required. Delayed 40S recycling after termination of a main ORF occurs once protein synthesis is complete and may therefore have limited consequences for TE. By contrast, after uORF translation, the post-termination 40S subunit must resume scanning and reacquire the factors needed to initiate translation at the main ORF. Delayed resolution of this complex could increase the likelihood of factor loss or 40S dissociation from the mRNA, thereby reducing downstream translation. Thus, a common role for EAD1–EAD2 in resolving post-termination complexes could explain both the ribosome queuing observed at main ORF stop codons and the selective translation defects associated with uORFs.

This model remains tentative, however, as the increased footprint density at stop codons in *ead1* could also reflect slower translation termination or impaired 80S ribosome splitting, rather than a specific defect in 40S recycling. Small-subunit profiling or translation complex profiling, TCP-seq (Archer et al., 2016; Young et al., 2021), in *ead* mutants will be needed to directly identify the accumulated ribosomal complexes and determine whether similar defects occur at uORF and main ORF stop codons.

### Auxin modulates the requirement for *EAD1* in uORF-dependent translation

Our ribosome profiling data also suggest that hormonal signals can modulate the consequences of *EAD1* loss. Auxin treatment moderately attenuated the reduction in TE of uORF-containing mRNAs in *ead1*, without substantially relieving the queuing of ribosomes at stop codons. This suggests that auxin does not restore the post-termination activity missing in the mutant but rather facilitates a subsequent step of reinitiation. A plausible mechanism is the auxin–TOR–S6K1-dependent phosphorylation of eIF3h, which promotes reinitiation after uORF translation (Schepetilnikov et al., 2013). In this scenario, the longer residence of post-termination 40S subunits at uORF stop codons in *ead1* would be partially compensated by an increased ability of these subunits to remain competent for reinitiation. Consistent with this interpretation, the penalty associated with start–stop uORFs, which we propose depends most directly on tRNA release, was the least attenuated by auxin. Although this hypothesis of a reinitiation timer is quite attractive, additional experiments will be required to test it.

### Translation reinitiation contributes to the regulation of plant development and hormone signaling

The reduced translation of *EIN2* in *ead1* mutants suggested that disruption of the *EAD* complex function contributes to the ethylene insensitivity of *ead1* and *ead2*. To test its physiological relevance, we compared genomic *EIN2* constructs containing either the native 5′ leader, with all seven uORFs intact, or a uORF-less version in which six out of seven upstream AUGs were mutated to TTG. While the native construct failed to complement the ethylene-insensitive phenotype of *ead2*, the uORF-less construct restored ethylene responsiveness in more than 60% of independent transformants. Conversely, its expression in WT plants caused pronounced ethylene hypersensitivity. These results demonstrate that uORF-mediated translational regulation of *EIN2* contributes to controlling ethylene responsiveness and that bypassing this regulation can overcome the signaling defect caused by loss of *EAD* activity.

Thus, translation reinitiation provides a means of fine-tuning the abundance of key signaling proteins and, consequently, plant hormone responsiveness. A similar role has been described for MCTS1–DENR in metazoans, where it promotes the reinitiation of regulatory factors involved in cell proliferation, circadian rhythms, and stress responses, including *ATF4*, *JAK2*, *CDK4* and *CLOCK* (Bohlen et al., 2020; Castelo-Szekely et al., 2019; Meurs et al., 2025). Our findings extend this concept to plants, showing that EAD1–EAD2 contributes to the translational regulation of central components of hormone signaling pathways, including the auxin response regulator *MP/ARF5* and the ethylene signaling component *EIN2*.

An important question that remains open is how EAD1–EAD2 activity is regulated. Our genomic complementation experiments demonstrate that uORF-mediated control of *EIN2* translation operates under wild-type conditions and has physiological consequences: removing the uORFs increases ethylene sensitivity. Together with the ability of uORF removal to restore ethylene responsiveness in *ead2* mutants, these findings suggest that EAD1–EAD2-dependent reinitiation contributes to setting EIN2 levels and, consequently, plant sensitivity to ethylene. This raises the possibility that modulation of EAD1–EAD2 activity by developmental or environmental signals could provide a means of adjusting hormone responsiveness. In metazoans, MCTS1–DENR activity is subject to post-translational regulation. Phosphorylation of DENR at Ser73 by cell-cycle kinases protects it from degradation during mitosis (Clemm Von Hohenberg et al., 2022), while phosphorylation of MCTS1 at Thr81 promotes its stability (Nandi et al., 2007). By contrast, phosphorylation of MCTS1 at Ser118, within the PUA domain, has been proposed to modulate its interaction with tRNA (Weisser et al., 2017). MCTS1 and DENR also show mutual dependence for protein stability, highlighting the importance of complex assembly in maintaining their abundance (Ahmed et al., 2018). Whether similar mechanisms regulate EAD1–EAD2 abundance or activity in plants, and whether the complex responds to developmental or hormonal signals, remains unknown. Given that different uORF architectures may impose distinct requirements for EAD1–EAD2 activity, such regulation could provide a means of selectively adjusting the translation of specific uORF-containing transcripts in response to physiological or environmental cues.

In conclusion, our findings identify EAD1–EAD2 as a conserved translation reinitiation complex in plants and reveal an important role for this mechanism in the selective translational regulation of key developmental and hormone-signaling genes. By linking uORF-dependent translation reinitiation to the control of hormone responsiveness and plant development, this study uncovers an additional layer of gene expression regulation in plants and highlights the importance of translational control in shaping plant growth and adaptation.

## MATERIALS AND METHODS

### Plant material

#### Identification of the *ead1* and *ead2* mutants

*ead1-1* (T4B8-2, pool 87) and *ead1-3* (T4D1-2, pool 79) were identified from the Chris Somerville collection of activation-tagged lines (ABRC) in Col-2 background via a forward genetics screen. Both alleles were isolated based on their moderate insensitivity to the ethylene precursor ACC in the triple response assay (Merchante and Stepanova, 2017). The mutants were backcrossed to Col-0 eight times before phenotypic analyses were performed. The mutants are fully sterile and need to be propagated and crossed as heterozygotes. The molecular identity of the *EAD1* gene was determined by T-DNA border rescue in *ead1-1* and *ead1-3* mutants as described (Alonso et al., 2003). A weaker allele of *EAD1, ead1-2* (Salk_029105), was isolated from the Salk T-DNA collection and harbors a promoter insertion. Additional sterile alleles of *EAD1* were identified (Supplementary Table 1) from EMS-mutagenized Col-0 based on their *ead*-like phenotypes and Sanger sequenced but could not be recovered due to their infertility. *EAD2* mutant defects were initially revealed through reverse genetics. *ead2-1* (RATM11-0001) was isolated from the <u>R</u>IKEN *Arabidopsis* <u>T</u>ransposon-tagged <u>M</u>utant (RATM) collection and is in the Nossen (No-0) background. The mutant was backcrossed to Col-0 three times before its phenotypic characterization and showed mild ethylene insensitivity in both Nossen and mixed Col/No-0 backgrounds. *ead2-2* was identified through forward genetics from an EMS-mutagenized Col-0 population for its insensitivity to the ethylene precursor ACC. Likewise, *ead2-3* was isolated based on its *ead*-like phenotype from the Salk_082643 T-DNA line ordered from ABRC for the mutation in the *FAAH3* gene (AT3G25660) (Fenech et al., 2025). *ead2-3* was found as an ethylene-insensitive segregant that does not carry the *FAAH3* T-DNA. Crosses between the newer *ead2* mutants and previously isolated *ead1* alleles revealed the lack of genetic complementation and prompted us to Sanger sequence *EAD2*, confirming their molecular identity. See Supplementary Table 1 for *ead1* and *ead2* mutant details.

#### Plant growth conditions and physiological assays

For all experiments, Arabidopsis thaliana seeds were surface-sterilized with a 50% (v/v) dilution of commercial bleach containing one drop of Triton X-100, followed by at least three washes with sterile distilled water. Seeds were plated on MS medium containing 4.33 g L⁻¹ MS salts, 10 g L⁻¹ sucrose, and 7 g L⁻¹ phytoagar, adjusted to pH 6.0 with 1 M KOH, and supplemented with the required additives. Plates were stratified in the dark at 4°C for 3 days, exposed to light for 2 h, wrapped in aluminum foil, and incubated at 22°C for 72 h before phenotypic analysis. For triple response assays, seeds were plated in MS plates supplemented with the indicated concentrations of 1-aminocyclopropane-1-carboxylic acid (ACC). Plants were propagated in a mixture of organic substrate and vermiculite (4:1, v/v) at 22°C, with a long-day (16 h light, 8 h dark) photoperiod (approximately 120 μmol photon m−2 s−1).

### Constructs

#### Yeast two hybrid constructs

To generate the EAD1-DBD bait construct (ANS392), the full-length coding sequence of *EAD1* was PCR amplified from the Michigan State University EST clone 115C14 in pZL2 (ANS 369) using primers AXI2-Not5’ and AXI2-Not3’ (Supplementary Table 7). The resulting fragment was subcloned into the NotI site of the yeast pANS1 bait vector (ANS381), a modified version of pAS2 (Durfee et al., 1993) engineered to contain a NotI restriction site in its polylinker. To generate pANS1, pAS2 was digested with BamHI and SalI), and a NotI-containing polylinker fragment was introduced by ligation. This fragment was generated by annealing the overlapping oligonucleotides pAS1-NotA and pAS1-NotB (Supplementary Table 7). The resulting pANS1 polylinker contains BamHI and NotI sites, while the original SalI site is lost. To make the EAD2-AD prey construct (ANS453), the full-length coding region of *EAD2* was lifted from the cDNA clone U18211 (ANS420) in pUNI51 collection of full-length cDNA clones (Yamada et al., 2003) and subcloned into the pACT2lox prey vector (ABRC stock CD3-619) using Cre-Lox recombination as designed by (Liu et al., 1998)). The resulting clones were verified by restriction digest and Sanger sequencing of the inserts.

#### uORF and uORF-less reporter constructs

Wild-type and uORF-less versions of the 5′ UTRs of *MP/ARF5*, *ETT/ARF3*, and *EIN2* were generated by PCR amplification using gene-specific primers (Supplementary Table 7). For *MP*, the wild-type *MP* 5’ UTR was amplified from the genomic BAC clone JATY61K04 (ANS614) using primers MPuORFF and MPuORFR, whereas the uORF-less version was amplified from *MPttg*-221-hRL (Nishimura et al., 2005) using the same primers. For *EIN2*, the wild-type *EIN2* 5‘UTR was amplified from the genomic clone JATY72J11 (TTAgro12) using primers KM107 and KM108 (Supplementary Table 7), and the uORF-less version was amplified from the recombineered BAC clone JAtY72J11* (TTAgro13) using primers KM107 and KM109 (Supplementary Table 7). All PCR products were first cloned into pENTR/D-Topo using the pENTR/D-Topo cloning kit (Invitrogen), generating the corresponding entry clones: *MPuORF*-pENTR (ANS616), *MPuORFless*-pENTR (ANS861), *ETTuORF*-pENTR (ANS865), *ETTuORFless*-pENTR (ANS863), and *EIN2uORF-pENTR* (TTColi7) and *EIN2uORFless-pENTR* (TTColi10). The inserts were subsequentially transferred into the binary vector pGWB5 (Nakagawa et al., 2007) using Gateway Clonase II (Invitrogen), generating the final p35S-driven GFP reporter constructs *35S:MPuORF-GFP*-pGWB5 (ANS627) and *35S:MPuORFless-GFP*-pGWB5 (ANS869); and *35S:EIN2uORF-GFP*-pGWB5 (TTColi13) and *35S:EIN2uORFless-GFP*-pGWB5 (TTColi16). All constructs were verified by restriction digest and Sanger sequencing of the inserts. *MP* and *ETT* constructs were transformed into *Agrobacterium tumefaciens* C58, producing strains KEM91 (*MPuORF*), KEM156 (*MPuORFless*). *EIN2* constructs were transformed into *A. tumefaciens* GV3101 producing the strains TTagro14 (*EIN2uORF*), and TTagro16 (*EIN2uORFless*). These constructs in *A. tumefaciens* were used for stable Arabidopsis transformation.

#### Constructs for EAD1 and EAD2 subcellular localization and co-immunoprecipitations

*EAD1* ORF was PCR-amplified from the aforementioned 115C14 (ANS 369) cDNA clone using primers EAD1GWF and EAD1GWR (Supplementary Table 7). *EAD2* ORF was PCR-amplified from the ABRC cDNA clone U18211 (ANS420) using primers At5g11900gwf and At5g11900gwr (Supplementary Table 7). The *EAD1* and *EAD2* PCR fragments were subcloned into pENTR/D-Topo to obtain ANS421/TTColi2 and ANS422/TTColi3, respectively, and transferred to pGWB5 and pGWB14 using Gateway Clonase II (Invitrogen), generating *35S:EAD1-GFP*-pGWB5 (TTColi20), *35S:EAD2-GFP*-pGWB5 (TTColi22), *35S:EAD1-3xHA*-pGWB14 (TTcoli30) and *35S:EAD2-3xHA*-pGWB14 (TTColi33). *eIF3h* and *GalDH* were used as controls. *eIF3h*-pENTR/D-Topo (ANS506) cDNA was ordered from ABRC (U16008) and transferred to pGWB6 using Gateway Clonase II (Invitrogen), generating the final *p35S:GFP-eIF3h*-pGWB6 (TTcoli46). All constructs were verified by restriction digest and Sanger sequencing of the inserts and were transformed into *A. tumefaciens* GV3101 producing the strains TTAgro18 (*EAD1-GFP*), TTAgro27 (*EAD2-GFP*), TTAgro30 (*eIF3h-GFP*), TTAgro18 (*EAD1-3xHA*) and TTAgro21 (*EAD2-3xHA*). *LGalDH-3xHA* (TTAgro36) was obtained from (Fenech et al., 2021).

#### Genomic *EIN2* constructs used in the *ead2* complementation experiments

The genomic clones of *EIN2* used for the *ead2* complementation experiments were generated by recombineering using the protocol described (Brumos et al., 2020). In short, the BAC clone JATY72J11 was introduced into SW105. The primers EIN2RPSLF and EIN2RPSLR were used to amplify the Universal *RPLS-Amp* cassette (Brumos et al., 2020), and the resulting PCR product was purified and used in a recombineering experiment to introduce the positive/negative selection *RPSL-Amp* cassette into the *EIN2* 5’UTR of the JATY72J11 clone to generate the *EIN2-RPSL-Amp* JAtY clone. The commercially synthesized *EIN2* uORFless sequence, in which the ATG start codons in the exonic sequence were replaced with TTG, was amplified using primers EIN2uORFlessF and EIN2uORFlessR. The resulting *EIN2* uORFless sequence was used to replace the *RPSL-Amp* cassette in the *RPSL-Amp* JAtY clone using a standard recombineering procedure to generate the *EIN2* uORFless TAC clone (JMA1946 and ALO435). The corresponding unmodified EIN2 genomic clones (JMA1944 and ALO433) were used as WT controls. Primers EIn2uORFLessTestF and EIn2uORFLessTestR were used to confirm recombination events and sequence the resulting uORF-less clones. As a control, we used the unmodified JAtY72J11 clone. We transformed the resulting JAtY clones into the *recA*- *A. tumefaciens* strain UIA143 pMP90 (https://pubmed.ncbi.nlm.nih.gov/9373144/) and used them for floral dip transformation of the corresponding Arabidopsis genotypes.

#### Venation Pattern Phenotype

The venation pattern of the cotyledons of Col-0, *ead1,* and *ead2* was analyzed and categorized as in (Amorim-Silva et al., 2019). In brief, cotyledons from 2-week-old seedlings were cleared by immersing them sequentially in 50% ethanol for 1 h, 99% ethanol overnight, and 50% ethanol for 1 h, and finally transferred to distilled water. Cotyledons were mounted on slides in 50% glycerol and visualized under a light microscope or using the Nikon AZ100 Multizoom microscope system.

#### Yeast two hybrid assay

*Saccharomyces cerevisiae* strain Y190 was transformed with *EAD1-DBD* (ANS392) and *EAD2-AD* (ANS453) plasmids and selected on SC–Trp (EAD1-DBD), SC–Leu plates (*EAD1-DBD*), and SC–His, Leu, Trp (*EAD1-DBD + EAD2-AD*), respectively. Control Bait and Prey constructs were used as a reference. Plates were incubated at 30°C, and the resulting colonies were picked and re-streaked. All transformants were tested for *LacZ* reporter activation by filter lifts and beta-galactosidase assay as described (Kim et al., 1997). *EAD1-DBD* and *EAD2-AD* individual transformants did not transactivate, but the colonies co-transformed with *EAD1-DBD + EAD2-AD* constructs developed blue color. His, Leu, Trp(+) colonies harboring *EAD1-DBD + EAD2-AD*, along with colonies carrying Bait + Prey positive control constructs, were picked and re-streaked on fresh SC–His, Leu, Trp plates supplemented with 25-50mM 3-aminotriazole (3AT).

#### *A. tumefaciens*-mediated transient gene expression in *N. benthamiana*

Transient expression in *N. benthamiana* leaves was performed by agroinfiltration as described (Merchante et al., 2015), using the GV3101 strain. Bacteria carrying the constructs of interest were grown overnight at 28°C in LB medium containing the appropriate antibiotics, collected by centrifugation (4,000 × g, 10 min), and resuspended in infiltration buffer (10 mM MES, pH 5.6, 10 mM MgCl₂, and 200 μM acetosyringone). Bacterial suspensions were mixed with the *p19* silencing suppressor strain adjusting the final OD₆₀₀ to 0.4 for each construct-containing strain and 0.2 for *p19*. After incubation in the dark for 3 h at room temperature, the mixtures were infiltrated into the abaxial side of leaves of 3- to 4-week-old *N. benthamiana* plants using a needleless syringe. Plants were maintained at 26°C under a 16 h light/8 h dark photoperiod for 48 h before further analysis.

#### Immunoblot analysis

Proteins were separated by SDS-PAGE and transferred onto PVDF membranes (Immobilon-P, Millipore) using wet electroblotting systems (Bio-Rad), following the manufacturer’s instructions. Membranes were incubated with the appropriate primary antibodies: mouse anti-GFP (1:1,000; sc-9996, Santa Cruz Biotechnology) or mouse anti-HA (1:3,000; H3663, Sigma-Aldrich), followed by peroxidase-conjugated anti-mouse IgG (1:80,000; A9044, Sigma-Aldrich). Immunoreactive proteins were detected using Clarity ECL Western Blotting Substrate or SuperSignal West Femto Maximum Sensitivity Substrate and imaged at different exposure times with a ChemiDoc XRS1 system (Bio-Rad). Membranes were subsequently stained with Coomassie brilliant blue R-250 to assess protein loading.

#### Co-Immunoprecipitations

Co-immunoprecipitation assays were performed as described (Kesten et al., 2022). Briefly, approximately 0.5 g of ground *N. benthamiana* leaves per sample was extracted in 1 mL/g of extraction buffer [50 mM Tris-HCl (pH 7.5), 150 mM NaCl, 10% glycerol, 10 mM EDTA (pH 8), 1 mM NaF, 1 mM Na₂MoO₄·2H₂O, 10 mM DTT, 0.5 mM PMSF, and 1% (v/v) protease inhibitor cocktail (P9599, Sigma-Aldrich)] supplemented with 0.5% (v/v) NP-40. Extracts were incubated for 30 min at 4°C with end-over-end mixing and centrifuged for 20 min at 9,000 rpm (9,056 × g). Supernatants were filtered through Poly-Prep columns (Bio-Rad), and 100 μL was retained as input. The remaining extracts were incubated for 2 h at 4°C with 15 μL of GFP-Trap agarose beads (Chromotek), adjusting the final NP-40 concentration to 0.2%. Beads were washed four times with detergent-free wash buffer and resuspended in 75 μL of 2× Laemmli sample buffer. Immunocomplexes were dissociated by heating at 70°C for 40 min. Input and immunoprecipitated samples were analyzed by 10% SDS-PAGE and immunoblotting as described above.

#### Polysome pelleting and polysome profiling

Extraction of polysome RNA was performed as described (Mustroph et al., 2009) with slight modifications. 14-day-old Arabidopsis rosettes or infiltrated *N. benthamiana* leaves were flash-frozen and ground to a fine powder in liquid nitrogen. Pulverized tissue was resuspended in Polysome Extraction Buffer (200 mM Tris-HCl [pH 9], 200 mM KCl, 200 mM Sucrose, 25 mM EGTA [pH 8], 35 mM MgCl2, 1.25% detergent mix [20% (w/v or v/v) of each of these four detergents in water: Brij-35, Triton X-100, Igepal CA 630 and Tween 20], 5 mM DTT, 100 µg/ml cycloheximide, and 50 µg/ml chloramphenicol). Extracts were filtered through three layers of Miracloth and centrifuged at 7,500 × g for 10 min. The supernatants were loaded onto 450 µL of a Sucrose Cushion (1,75 M sucrose, 400 mM Tris-HCl [pH 9], 200 mM KCl, 5 mM EGTA, 25 mM MgCl_2_, 5 mM DTT, 50 µg/ml cycloheximide, and 50 µg/ml chloramphenicol) and centrifuged at 40,000 rpm in a Hitachi P40ST rotor for 3.5 h, at 4 °C. The supernatants were discarded. Polysome pellets were briefly washed with ice-cold distilled water, resuspended in 300 µL of Polysome Resuspension Buffer (200 mM Tris-HCl [pH 9], 200 mM KCl, 25 mM EGTA [pH 8], 35 mM MgCl_2_, 5 mM DTT, 100 µg/ml cycloheximide, and 50 µg/ml chloramphenicol), layered on top of a 12.5 mL 10%–50% sucrose density gradient (40 mM Tris-HCl (pH 8.4), 20 mM KCl, 10 mM MgCl2, 50 µL/mL Cycloheximide, 50 µL/mL Chloramphenicol) and centrifuged at 36,300 rpm for 2.5 h, at 4 °C in a SW40 rotor. After ultracentrifugation, the gradient was monitored at A256 nm while being fractionated into 600 μL fractions using a density gradient fractionation system (BioComp Instruments).

#### Alphafold structural predictions and analysis

The full-length sequences of EAD1 and EAD2 were used to model both individual protein structures and their interaction using AF3 (www.alphafoldserver.com). To validate the predictions, structures were aligned to their human homologues MCTS1 (PDB 3R90 and 5VYC, MCTS1 alone and bound to the small ribosomal subunit, respectively) for EAD1, DENR PDB 6MS4 for EAD2(N), and PDB 5VYC for EAD2(C) using Matchmaker in ChimeraX (Meng et al., 2023). The interaction EAD1-EAD2 model was structurally aligned to the crystal structure of the 40S ribosome in complex with MCTS1 and DENR. Root mean square deviation between models and experimental structures was calculated with ChimeraX.

#### RNA extraction and expression analysis

RNA was extracted following the SDS/acid phenol method followed by LiCl precipitation (Merchante et al., 2015). Total RNA was DNase-treated (TURBO DNase Ambion) and reverse-transcribed (iScript Bio-Rad) following manufacturers’ recommendations. cDNA was used as a template for real-time qPCR using SSoFast Eva Green Supermix (Bio-Rad). *CBP20* (*At5g44200*) was used as the reference gene. Primers used are listed in Supplementary Table 7. Two independent transgenic lines were analysed for each construct, with each sample measured in three technical replicates. Relative transcript abundance was calculated using the 2^−ΔΔ*Ct*^method (Livak and Schmittgen, 2001)

#### Ribosome profiling and RNA-seq

Wild-type and *ead1* seedlings were obtained as siblings from the segregating progeny of *ead1-1/+* plants carrying the *35Sp:5′MP-GFP* WT reporter (line 7), and selected using the triple response assay (Merchante and Stepanova, 2017). Selected seedlings were then grown for two weeks in constant light at 22°C in ½ MS plates with 1% sucrose. For each genotype, half of the plates were treated with 10 µM IAA for 4 h, while the remaining plates received the mock treatment. Ribo-seq and RNA-seq libraries were prepared using the TruSeq Ribo Profile kit from Illumina following the manufacturer’s recommendations. Two biological replicates were analyzed for each genotype and condition.

#### Ribo-seq data analysis

Reads were processed with the riboflow v1.0.0 workflow. Adapters and low-quality reads were removed with fastp v1.4.0 (Chen et al., 2018). Reads derived from rRNA, tRNA, snoRNA and snRNA (Ribo-seq) or rRNA (RNA-seq) were removed by alignment with Bowtie 2 (Langmead and Salzberg, 2012), and the remaining reads were aligned to the TAIR10 genome (Araport11 annotation) with STAR 2.7.11b (Dobin et al., 2013), retaining only uniquely aligned Ribo-seq reads; multimapping RNA-seq reads were not counted. Because the libraries lacked unique molecular identifiers and the size-selected RNA-seq libraries have limited fragment diversity, duplicate reads were marked with SAMtools (Danecek et al., 2021) but retained. Organellar genes were excluded from all analyses. Ribosome P-site offsets were determined for each library and read length from transcriptome-projected alignments with riboWaltz (Lauria et al., 2018), and reads were counted per gene with featureCounts (Liao et al., 2014). Changes in mRNA levels (exon counts) were analyzed with DESeq2 (Love et al., 2014) using the design ∼ replicate + genotype × treatment, and changes in ribosome footprints (CDS counts) with the design ∼ genotype within each treatment. Changes in TE were analyzed with the deltaTE approach (Chothani et al., 2019), fitting a single DESeq2 model to the combined Ribo-seq and RNA-seq CDS counts with the design ∼ replicate + assay × genotype × treatment, in which the assay × genotype interaction estimates the change in TE between *ead1* and the wild type. Unshrunken (maximum-likelihood) effect sizes are reported, P values were adjusted with the Benjamini–Hochberg method, and genes with FDR < 0.05 were considered significant. Because RNA-seq reads from the *MP* 5′ leader include reads from the *35Sp:5′MP-GFP* reporter, *MP* mRNA abundance and TE were calculated from RNA-seq reads overlapping the *MP* coding sequence, normalized with the size factors of the joint DESeq2 model, and compared between genotypes with a linear model of per-library log2 TE including genotype, treatment and their interaction. Gene Ontology (biological process) enrichment was tested with a one-sided hypergeometric test using the TAIR annotations distributed by the Gene Ontology Consortium (propagated to parent terms; terms with 15–800 annotated genes), all genes tested in the corresponding contrast as background and Benjamini–Hochberg adjustment (FDR < 0.01); redundant terms (Jaccard index ≥ 0.6 with a more significant term) were removed.

For uORF analyses, one representative transcript per gene (the isoform with the longest CDS) was used. uORFs were defined as all AUG-initiated ORFs terminating at an in-frame stop codon within the 5′ leader, without a minimal length. uORFs of any length were considered translated when at least five P-sites (27–35-nt reads) from the pooled mock-treated wild-type libraries mapped to the first nucleotide of their start codon. Each gene was assigned to a class according to its shortest translated uORF. Differences between classes in the proportion of genes with reduced TE were tested with Fisher’s exact test, and the effect of each class on TE change was estimated with a linear model that included log2 mRNA abundance, log2 5′ leader length and log2 CDS length as covariates (heteroskedasticity-consistent standard errors).

For stop-codon metagene analyses, P-sites from 26–30-nt reads were assigned to the longest transcript of each gene using the library- and length-specific riboWaltz offsets. Nuclear protein-coding genes with a CDS of at least 300 nt, a 3′ UTR of at least 33 nt and at least 30 P-sites in the CDS body (excluding the first 45 and last 60 nt) in each of the eight Ribo-seq libraries were included (12,753 genes). For each gene and library, P-site counts around the stop codon were divided by the mean P-site density in the CDS body and averaged across genes. Windows were defined a priori from the footprint length: terminating ribosomes (P-site on the last sense codon, positions –3 to –1 relative to the first nucleotide of the stop codon), ribosomes queued one footprint (∼30 nt) upstream (codons –12 to –10) and an upstream control window (codons –22 to –20). The effect of genotype on each window was tested with a linear model on log2-transformed values from the eight Ribo-seq libraries, with genotype and treatment as factors. For per-gene analyses, counts were pooled across the four libraries of each genotype and normalized to CDS-body counts; genes with at least 20 P-sites in the corresponding window were included.

#### Analysis of auxin effects and gene-level footprint profiles

The genotype × treatment interaction on TE was tested using the assay × genotype × treatment term of the deltaTE model fitted to CDS counts without shrinkage (Benjamini–Hochberg adjustment). Aggregate attenuation was assessed (i) by comparing the variance of per-gene TE changes in control and auxin-treated seedlings after subtracting the noise variance estimated from the difference between replicates (12,352 genes with at least 50 raw counts in all 16 libraries); and (ii) by weighted linear models of the per-gene TE changes under each condition, and of their interaction, as a function of uORF class, with log2 mRNA abundance, log2 5′ leader length and log2 CDS length as covariates. For stop-codon windows, the interaction was tested with a genotype × treatment linear model on library-level values. For gene-level profiles (Fig. 4D), P-site counts and RNA-seq read coverage were normalized with DESeq2 size factors computed separately for each assay and averaged over the two control replicates of each genotype. Footprint ratios between the *EIN2* 5′ leader (or individual codons) and the CDS were calculated for each library and compared between genotypes with a linear model including treatment as a factor.

#### Use of AI tools

Claude Opus 5 and Claude Opus 5.5 were used to help write and run code for the downstream analysis of the Ribo-seq and RNA-seq data, to prepare the corresponding figure panels and supplementary tables, and to draft and edit parts of the manuscript text. The authors directed all analyses, checked the results against the underlying data, revised all text, and take full responsibility for the content.

## ACKNOWLEDGEMENTS AND FUNDING

We are grateful to Jeonga Yun for technical assistance with characterizing the 5‘MP-GFP reporter lines, and to Mario Fenech-Torres and Miguel A. Botella for theLGalDH-3xHA construct.

This work was supported by National Science Foundation grants 2327912, 1940829, 2503590, 1650139, and 1444561 to JMA and ANS, and 1750006 to ANS; by the Research Capacity Fund (HATCH) project awards 7005468 and 7005482 from the U.S. Department of Agriculture’s National Institute of Food and Agriculture to JMA and ANS; and by the Spanish grants PID2021-123240NB-I00 funded by MCIN/AEI/10.13039/501100011033 and by ERDF/EU, and CNS2023-143737 funded by MCIN/AEI/10.13039/501100011033 and by the European Union NextGenerationEU/PRTR to CM.

## AUTHOR CONTRIBUTIONS

ANS, JMA, and CM conceived and designed the research, performed the experiments, and wrote the manuscript. HC and AK carried out the bioinformatic analyses. MP-A performed the Ribo-seq experiments. BV-A and GS-C performed the *ead2* complementation assays using genomic WT and uORF-less EIN2 constructs. LG carried out the polysome association assays, cotyledon venation pattern measurements, and mCherry-GFP colocalization imaging. LG and BV-A conducted the 5′*EIN2-GFP* expression analyses in *ead1*. JL-J performed the AlphaFold structural analyses. TH provided the *ead2-1* allele.

