## Supplementary Information for "An evolutionarily conserved mechanism of gene-specific translation reinitiation controls EIN2 expression and ethylene sensitivity in plants"

* To whom correspondence should be addressed: jmalonso@ncsu.edu and merchante@csic.es


**Supplementary Table 1:** Mutant alleles of *EAD1* and *EAD2*.

**Supplementary Table 2 (Excel):** Distribution of reads among 5'UTR, CDS and 3'UTR, and replicate correlation, for the *ead1* Ribo-seq and RNA-seq libraries (WT and ead1, mock and 10 µM IAA for 4 h, two replicates each).

**Supplementary Table 3 (Excel**): Changes in mRNA abundance in *ead1* relative to WT (mock-treated seedlings), and Gene Ontology terms enriched among genes with increased or decreased mRNA.

**Supplementary table 4 (Excel**): mRNAs differentially translated *ead1* vs WT

**Supplementary table 5 (Excel):** uORF-containing differentially translated mRNAs

**Supplementary table 6. (Excel):** Effect of auxin

**Supplementary table 7.** List of primers used in this study

**Supplementary figure 1.** Developmental and hormone-response phenotypes of *ead* mutants.

**Supplementary figure 2.** EAD1 and EAD2 are structurally conserved Arabidopsis orthologs of the eukaryotic translation factors MCTS1/DENR and Tma20/Tma22.

**Supplementary figure 3.** Subcellular localization of EAD1 and EAD2.

**Supplementary figure 4.** Quality assessment and characterization of RNA-seq and Ribo-seq libraries.

**Supplementary figure 5.** GO categories of mRNA up and downregulated in ead1 vs WT under mock treatment.

**Supplementary figure 6.** *MP/ARF5* expression and ribosome footprint distribution in WT and *ead1* seedlings.

**Supplementary Table 1. Mutant alleles of *EAD1* and *EAD2*.**
In bold, lines used in this study. *Lines that were lost

| Allele | Origin | Background | Reference | Resistance marker | Mutation | Position |
|---|---|---|---|---|---|---|
| ***ead1-1*** | ABRC CS31198-CS31201 (Chris Sommerville activation tagging) | Col (Col-2 backcrossed 8 times to Col-0) | T4B8-2 | Basta (Good) | T-DNA insertion 31 bp upstream of ATG | $2^{nd}$ exon |
| *ead1-2* | SALK_029105 | Col-0 | 029105 | Kanamycin (lost) | T-DNA insertion 336 bp upstream of ATG | Promoter (18 bp upstream of transcription start site) |
| ***ead1-3*** | ABRC CS31166-CS31169 (Chris Sommerville activation tagging) | Col (Col-2 backcrossed 8 times to Col-0) | T4D1-2 | Basta (Good) | T-DNA insertion at +2130 bp (relative to the ATG start codon, A= +1) | $8^{th}$ exon |
| *ead1-4** | EMS mutagenesis | Col-0 | TB7C | N/A | nt G789A | Disrupted the splice junction at the last base of the 3rd intron |
| *ead1-5** | EMS mutagenesis | Col-0 | TG9D | N/A | nt G858A | Disrupted the splice junction at the first base of the 4th intron |
| *ead1-6** | EMS mutagenesis | Col-0 | TM6E | N/A | nt G958A | Disrupted the splice junction at the last base of the 4th intron |
| ***ead2-1*** | RATM11-0001 | No-0 (backcrossed 3 times to Col-0) | *peo1-N* | Hygromycin | | 1st intron |
| ***ead2-2*** | EMS mutagenesis | Col-0 | *peo1-TL12g* | N/A | nt G1955A aa Trp178-Stop | 6th exon |
| ***ead2-3*** | Salk_082643 | Col-0 | *peo1-34* | Kanamycin (lost) | | |

**Comentado [KM1]:** One number is missing. Check the Salk webpage!

### Supplementary Table 7. Primers used in this study

| Name | Sequence 5´- 3´ | Application | Target |
|---|---|---|---|
| RP193 | CATACTCATTGCTGATCCATGTAGATTTC | DWLB1 to genotype the activation tag lines | |
| RP191 | TACTCATCTGATACCTCAGAGCAG | To genotype *ead1-1*. Forwar primer. To use in combination with RP192 for the WT band and with RP193 for the mutant band. | *EAD1* |
| RP192 | CAAGTAGAAGGGAGTGAGTTCTCG | To genotype *ead1-1*. Reverse. | *EAD1* |
| RP354 | CCTGGGGTTTGGTTCCTGTA | To genotype *ead1-3*. Forward primer. To use in combination with RP355 for the WT band. | *EAD1* |
| RP355 | AGCTAAGGTTGACGTTCCCT | To genotype *ead1-3*. Reverse primer | *EAD1* |
| RP196 | GAGAGAACATAAAAGGAGACC | To genotype *ead1-3*. To use in combination with RP193 for the mutant band. | *EAD1* |
| RP228 | ACCGTGTCTATGTGTGTGCT | To genotype *ead2-2*. Forward primer. To use in combination with RP229, then digest the band with BsuRI (cuts the WT band) | *EAD2* |
| RP229 | ATCACCGGTTTGGCCAATGA | To genotype *ead2-2.* Reverse primer | *EAD2* |
| pAS1-NotB | TCGCCGCGGCCGCAG | Reverse to generate pANS1 from pAS2 (Durfee et al., 1993) | |
| MPuORFF | CACCATCCGGAACCAAAGAAAGAAACTGTGTGG | Forward. Cloning of the 5´UTR of *MP/ARF5* | *5´UTR MP/ARF5* |
| MPuORFR | CATACAGAGAGATTTTTCAATGTTCTG | Reverse. Cloning of the 5´UTR of *MP/ARF5* | *5´UTR MP/ARF5* |
| ETTuORFF | CACCTAGTATCAACATTGCAAAGAAACTGTTG | Forward. Cloning of the 5´UTR of *ETTIN/ARF3* | *5´UTR ETTIN/ARF3* |
| ETTuORFR | CATTAAAGAGAGAGAAACAGAGATAAAGATAAGAGC | Reverse. Cloning of the 5´UTR of *ETTIN/ARF3* | *5´UTR ETTIN/ARF3* |
| KM107 | CCTAAATCTATCTGATAATATAATTACTCAGAGTAG | Reverse. Cloning of the 5´UTR of *EIN2* | *5´UTR EIN2* |
| KM108 | CACCATCTCTCTCTTTCGATGGAACTGAG | Forward. Cloning of the 5´UTR of *EIN2* | *5´UTR EIN2* |
| KM109 | CACCATCTCTCTCTTTCGTTGGAACTGAG | Forward. Cloning of the 5´UTR uORFless of EIN2 | *5´UTR EIN2* |
| EIN2RPSLF | TCTCTCACTGAGACTATTGTTGTTAGGTCAACTTGCGATCGGAGGTGGAGGTGGAGCT | Forward to amplify the Universal RPLS-Amp cassette | |
| EIN2RPSLR | CAGACCTTCTTCTTATTTGCTGCTTCAAGGAGAGAGATCAGGCCCCAGCGGCCGCAGCAG | Reverse to amplify the Universal RPLS-Amp cassette | |

| | | | |
|---|---|---|---|
| EIN2uORFlessF | TCTCTCACTGAGACTATTGTTGTTAGGTCAACTTGCGATCTTGGCGATTTCGAAGGTGAC | Forward to amplify *gEIN2* uORF-less | *EIN2* |
| EIN2uORFLessR | CAGACCTTCTTCTTATTTGCTGCTTCAAGGAGAGAGATCAAACAACAATCAGCTAAGTTG | Reverse to amplify *gEIN2* uORF-less | *EIN2* |
| EIN2uORFLessTestF | CTCTCTTTCGATGGAACTGAGC | Forward to confirm recombination events and sequence the resulting uORF-less clones | *EIN2* |
| EIN2uORFLessTestR | TTCTTTACCTAATAATAGCTG | Reverse to confirm recombination events and sequence the resulting uORF-less clones | *EIN2* |
| EAD1GWF | CACCATGTTTAAGAAGTTTTGTTTGG | Forward to generate the pENTR/D-Topo EAD1 clone | *EAD1* |
| EAD1GWR | GTCTAGTCGTTCCATCTTCCAG | Reverse to generate the pENTR/D-Topo EAD1 clone | *EAD1* |
| At5g11900gwf | CACCATGGCAGAGAAGCTTGAGCC | Forward to generate the pENTR/D-Topo EAD2 clone | *EAD2* |
| At5g11900gwr | TTACCAGCCTGAACCTTCTTCC | Reverse to generate the pENTR/D-Topo EAD2 clone | *EAD2* |
| RP88 | AATCGCCATGGAAGAGGAGAC | Forward for qPCR studies | *CBP20* |
| RP89 | GAATCGTGGGTTCTTCTCCGGTC | Reverse for qPCR studies | *CBP20* |
| RP133 | ACCATCTTCTTCAAGGACGAC | Forward for qPCR studies | *GFP* |
| RP134 | AACTCCAGCAGGACCATGTG | Reverse for qPCR studies | *GFP* |

**Supplementary Figure 1. Developmental and hormone-response phenotypes of *ead* mutants.**

**A.** Representative 14-day-old seedlings grown on MS medium. Seeds were germinated in the dark for 72 hours.

**B.** Adult plants displaying reduced fertility and altered shoot architecture.

**C.** Quantification of cotyledon vascular pattern defects. Destained cotyledons from two-week-old Col-0, *ead1, and ead2* seedlings were observed to classify their vascular patterning. Left: Photos of the vascular pattern categories classified as described in (Amorim-Silva et al., 2019). Right: percentage of cotyledons displaying each venation pattern category in the indicated genotypes. More than 23 cotyledons were analyzed per genotype.

**Supplementary Figure 2. EAD1 and EAD2 are structurally conserved Arabidopsis orthologs of the eukaryotic translation factors MCTS1/DENR and Tma20/Tma22.**

**A.** Schematic representation of the gene structures of *EAD1* (*At1g09150*) and *EAD2* (*At5g11900*) showing exon–intron organization and the positions of the mutant alleles used in this study. Black boxes, gray boxes, and solid lines indicate exons, UTRs, and introns, respectively. Red triangles indicate the location of the indicated mutations. In bold: mutants used in this study.

**B.** Multiple sequence alignments of EAD1 and EAD2 with their yeast (Tma20 and Tma22), mammalian (MCTS1 and DENR), and *Drosophila* orthologs. Conserved amino acid residues are highlighted in black. The conserved PUA (EAD1) and SUI1 (EAD2) domains are indicated. Residues involved in different functional regions and molecular interactions are highlighted according to the color code. Blue boxes mark residues contributing to the DENR–MCTS1 interaction interface. In MCTS1 these include Leu82, His86, Lys139, Gln140, His141, Leu170 and Trp175, while the corresponding interaction surface in DENR includes Tyr33, Glu42, Tyr43 and Tyr46. Red boxes mark residues involved in ribosomal binding: residues in the N-terminal domain of MCTS1 that interact with helix h24 of 18S rRNA (Gln16, Lys18, Ser20, Lys23, Lys46 and Lys47), and residues in the C-terminal SUI1-like domain of DENR that contact helix h44 of 18S rRNA (Pro121, Arg122, Lys124, Lys125, Lys126, Lys142, Arg146, Lys151 and Gln167). Pink boxes indicate residues in the MCTS1 PUA domain involved in tRNA binding, including Phe104, Lys99, Lys103, Lys139 and Asn171. Orange boxes indicate the zinc-finger motif in the N-terminal region of DENR, including the four conserved cysteine residues (Cys34, Cys37, Cys44 and Cys53) involved in zinc coordination and required for DENR–MCTS1 heterodimerization. Asterisks indicate residues subject to post-translational modifications: Ser73 in DENR, phosphorylated by CDK1/CDK2, and Thr117 and Ser118 in MCTS1, phosphorylated by CDC2. Residue numbering refers to the human DENR and MCTS1 proteins (Ahmed et al., 2018; Clemm Von Hohenberg et al., 2022; Lomakin et al., 2019, 2017; Weisser et al., 2017).

Protein accession numbers (UniProt codes) used for the multiple sequence alignments are: human MCTS1 (Q9ULC4) and DENR (O43583), yeast Tma20 (P89886) and Tma22 (P47089); and Drosophila MCTS1 (Q9W445) and DENR (Q9VX98).

**C.** Structural superposition of the AlphaFold-predicted EAD1 model (cyan) and the experimentally determined crystal structure of human MCTS1 (grey; PDB 3R90), revealing extensive structural conservation between both proteins. The AlphaFold prediction showed very high confidence across most of the EAD1 sequence (predicted local distance difference test, pLDDT 94.1), and the two structures superimpose with an RMSD of 0.97 Å over 168 aligned Cα atoms.

**D.** Structural superposition of the AlphaFold-predicted EAD2 model (yellow/orange) with the experimentally determined N-and C-terminal regions of human DENR (grey; PDB 6MS4) reveals conservation of the resolved region (RMSD = 1 Å for the N-ter and 1.8 Å for the C-ter). The predicted structure of EAD2 showed a modular architecture: the C-terminal domain was predicted with very high confidence (mean pLDDT 91.6), the N-terminal region with moderate to high confidence (mean pLDDT 67.8), and the central region with very low confidence (mean pLDDT 43.7).

**Supplementary Figure 3. Subcellular localization of EAD1 and EAD2.**

**A.** Representative confocal images of *N. benthamiana* leaves transiently expressing the indicated GFP fusion proteins. Free GFP and GFP–eIF3h, a cytosolic translation initiation factor, were included as controls.

**B.** Representative confocal images showing the nuclear and nucleolar accumulation of EAD1–eGFP. Fluorescence intensity profiles along the yellow lines are shown for EAD1–eGFP and free eGFP. a.u., arbitrary units.

**C.** Representative confocal images of *N. benthamiana* leaves co-expressing EAD1–eGFP with free mCherry (top) or EAD2–mCherry (bottom). Fluorescence intensity profiles along the indicated lines show the distribution of EAD1–eGFP together with mCherry or EAD2–mCherry, respectively. a.u., arbitrary units.

**Supplementary Figure 4**. **Quality assessment and characterization of RNA-seq and Ribo-seq libraries.**

**A-B.** Features of the Ribo-seq libraries from mock-treated seedlings. **A.** Footprint length distribution. **B.** Ribosome P-site density around the start codon at single-nucleotide resolution (0, first nucleotide of the AUG), normalized to each gene's coding-sequence

(CDS) density and averaged over 12,609 genes; the percentage of P-sites in the annotated reading frame (positions +15 to +60) is given for each genotype. Lines represent the means of the two mock libraries of each genotype.

**C.** Density of mRNA fragments and ribosome footprints in protein- and non–protein coding sequences in mock (left) and in auxin treatment ((10 µM IAA, 4 h, right).

All panels, two biological replicates per genotype and treatment; P-sites were assigned to 26–30-nt footprints with riboWaltz offsets.

**Supplementary Figure 5. GO categories of mRNA up and downregulated in ead1 vs WT under mock treatment.** Gene Ontology biological-process terms most enriched among mRNAs increased (left; 2,249 genes) or decreased (right; 2,400 genes) in *ead1-1 35S:MP-GFP WT* (FDR < 0.05), relative to all genes tested; one-sided hypergeometric test with Benjamini–Hochberg FDR; the seven most significant non-redundant terms are shown.

**Supplementary Figure 6. MP/ARF5 expression and ribosome footprint distribution in WT and ead1 seedlings.**

**A.** Changes in mRNA levels, ribosome footprints, and TE of *MP/ARF5* in *ead1 35S:MP-GFP WT* relative to WT in control and auxin-treated seedlings (10 µM IAA, 4 h). mRNA abundance and TE were calculated from RNA-seq reads in the coding sequence only, because reads from the *MP* 5' leader include those of the *35Sp:5'MP-GFP* reporter. Bars, log2 fold change; error bars, standard error; ns, FDR ≥ 0.05; *, FDR < 0.05; **, < 0.01; ***, < 0.001; ****, < 0.0001.

**B.** Ribosome footprint (P-site) density and RNA-seq read coverage along the *MP/ARF5* locus in WT and ead1 seedlings grown under control conditions. Values are means of two biological replicates after normalization with DESeq2 size factors; WT and ead1 tracks of the same type share the same scale (range in brackets). Left, whole gene (footprints summed and RNA coverage averaged in 10-nt bins). Right, enlarged view of the 5' leader and the first 60 nt of the *MP/ARF5* CDS (footprints in 3-nt bins; transcript coordinates). Gene model in blue, uORFs in orange.
