## Supplementary Figures for "An evolutionarily conserved mechanism of gene-specific translation reinitiation controls EIN2 expression and ethylene sensitivity in plants"

### Supplementary Figure 1

**A**

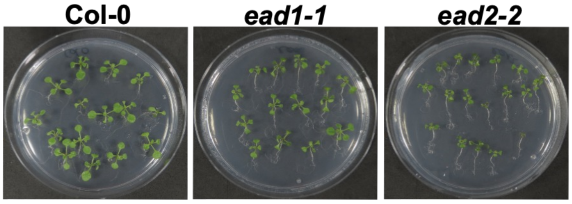


**B**

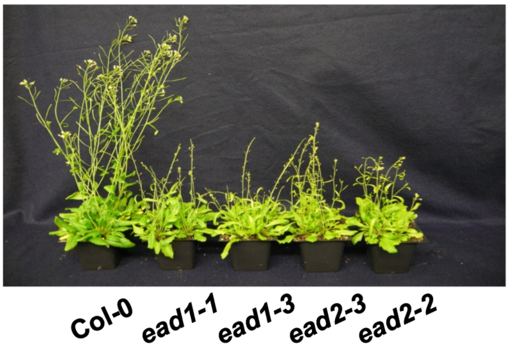


**C**

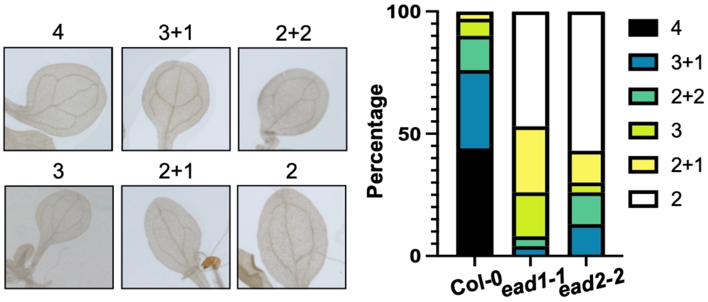

### Supplementary Figure 2

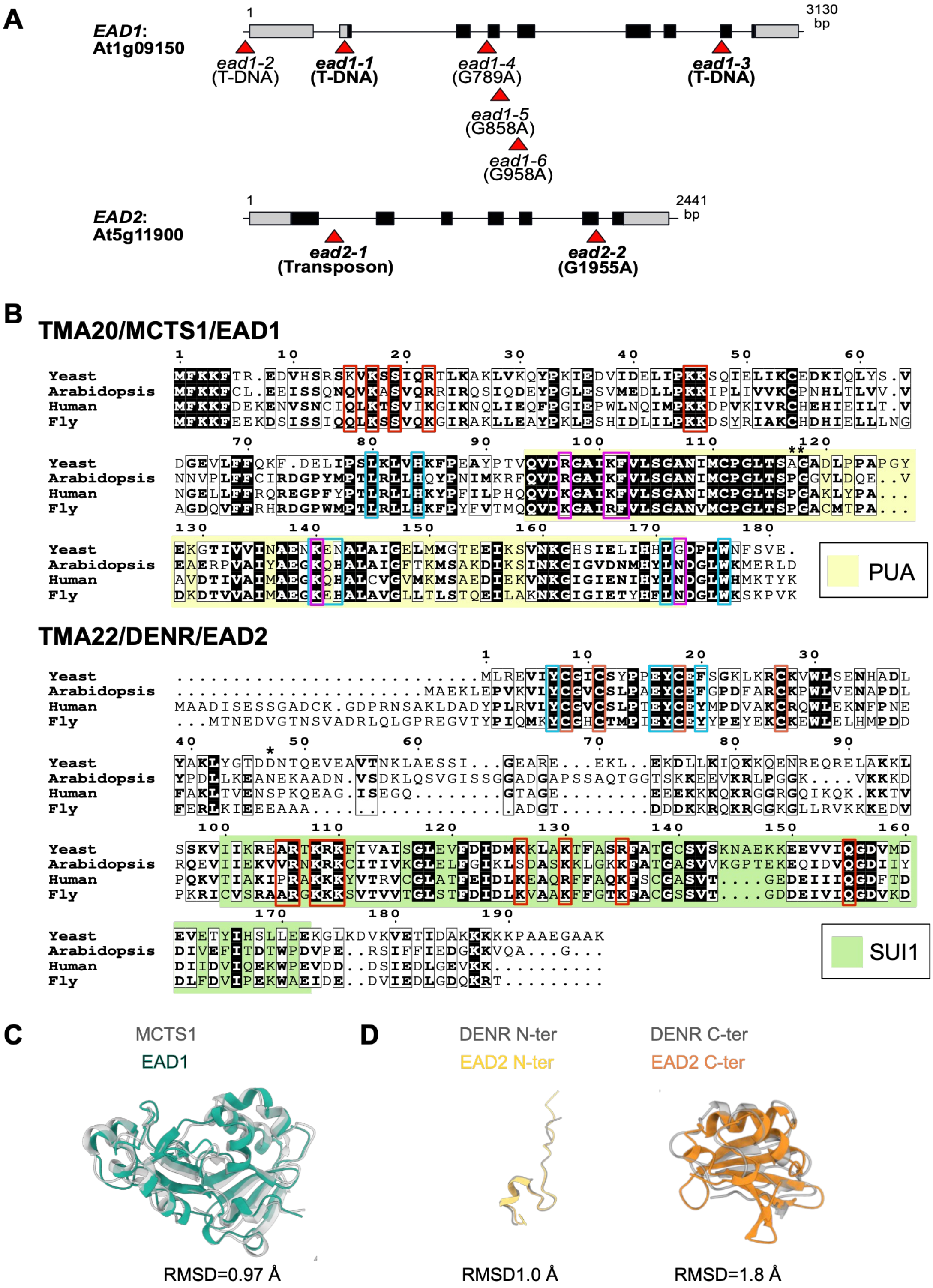

### Supplementary Figure 3

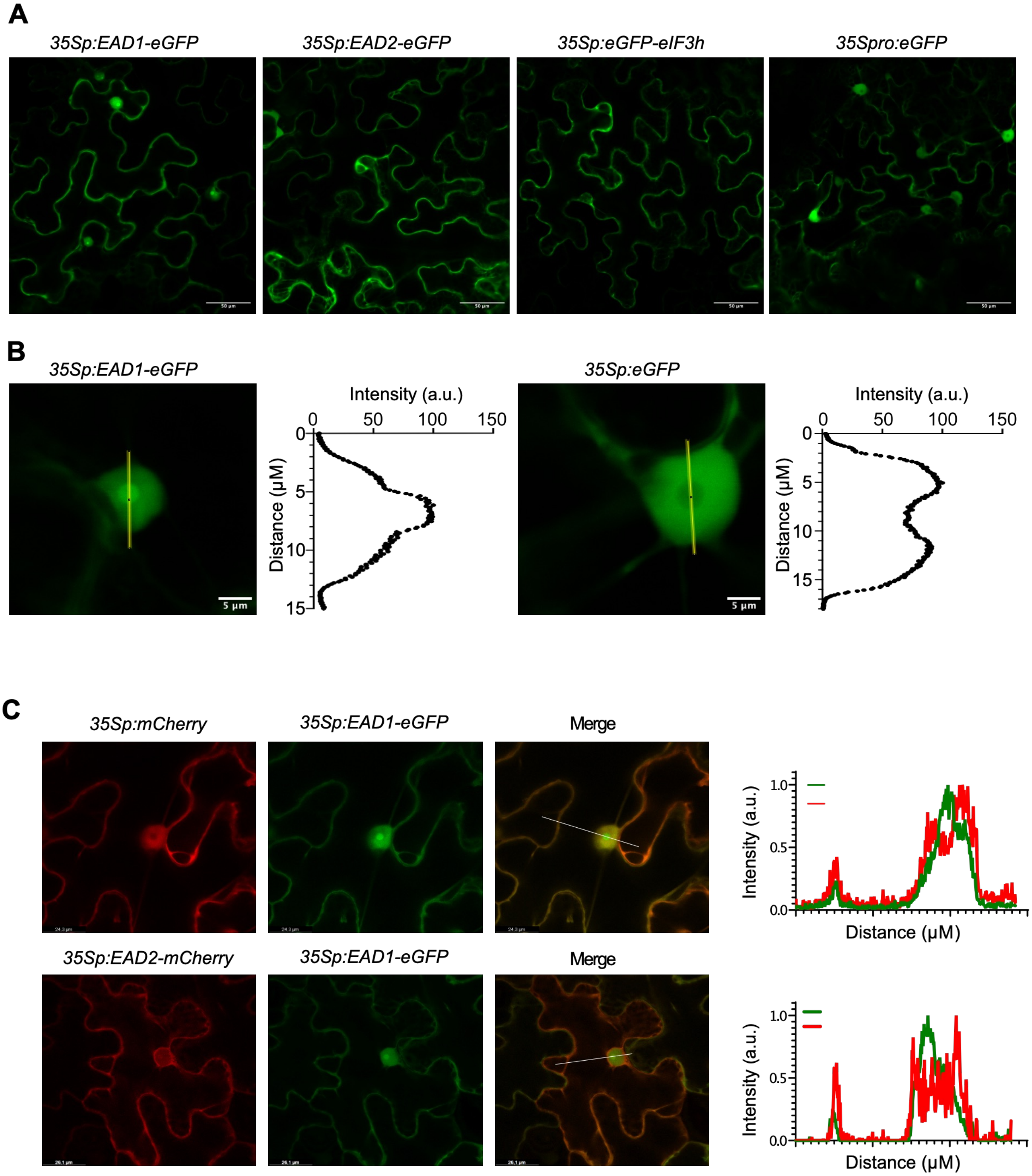

### Supplementary Figure 4

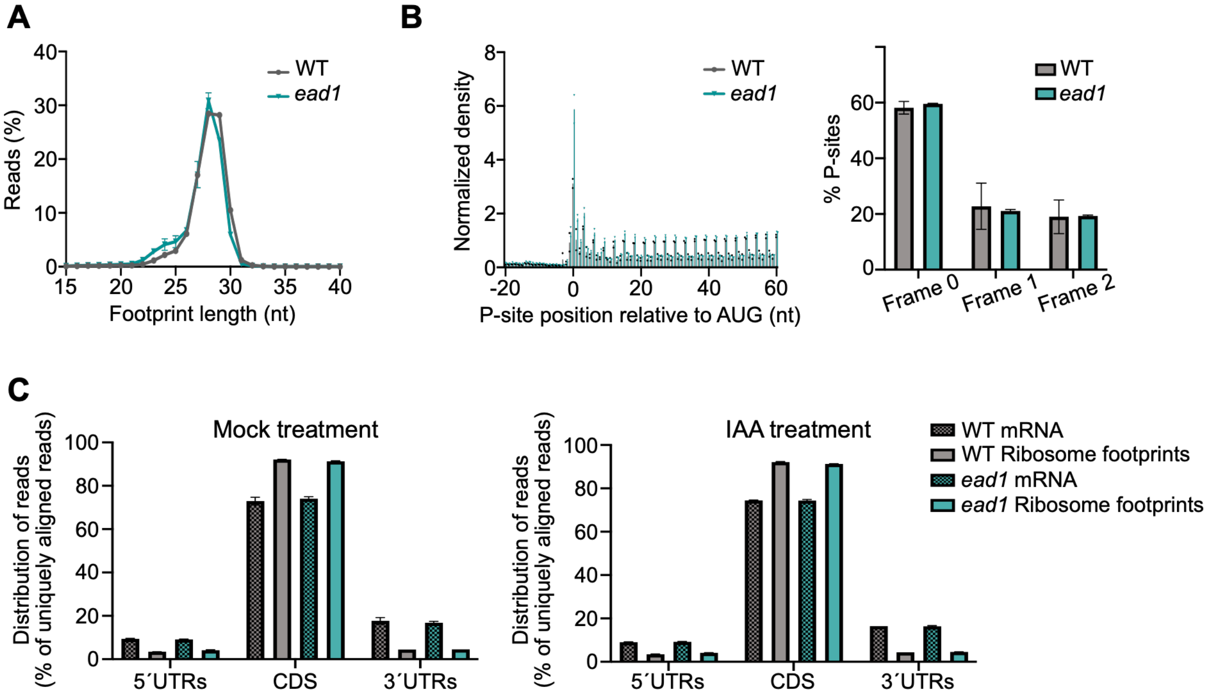

### Supplementary Figure 5

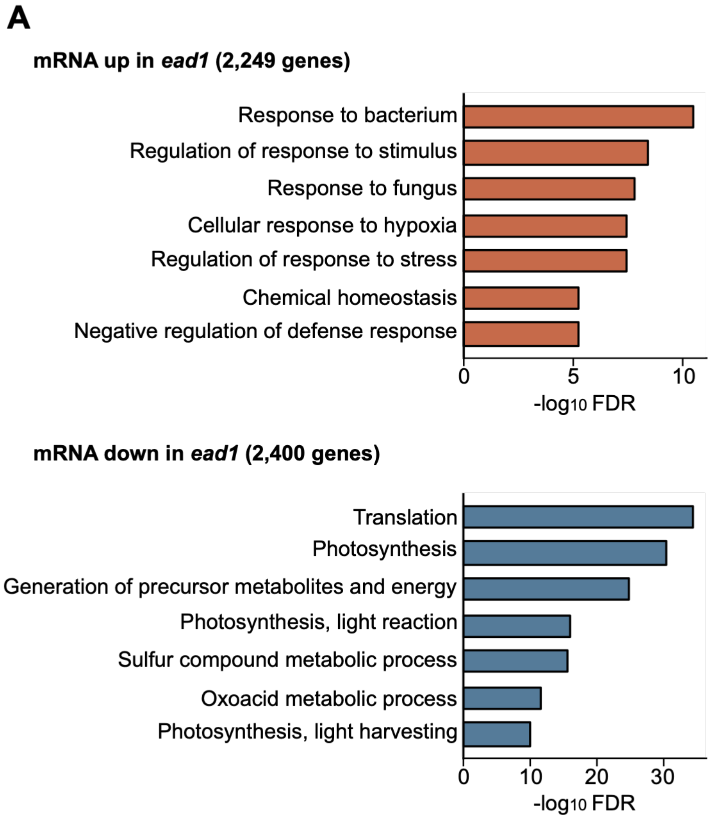

### Supplementary Figure 6

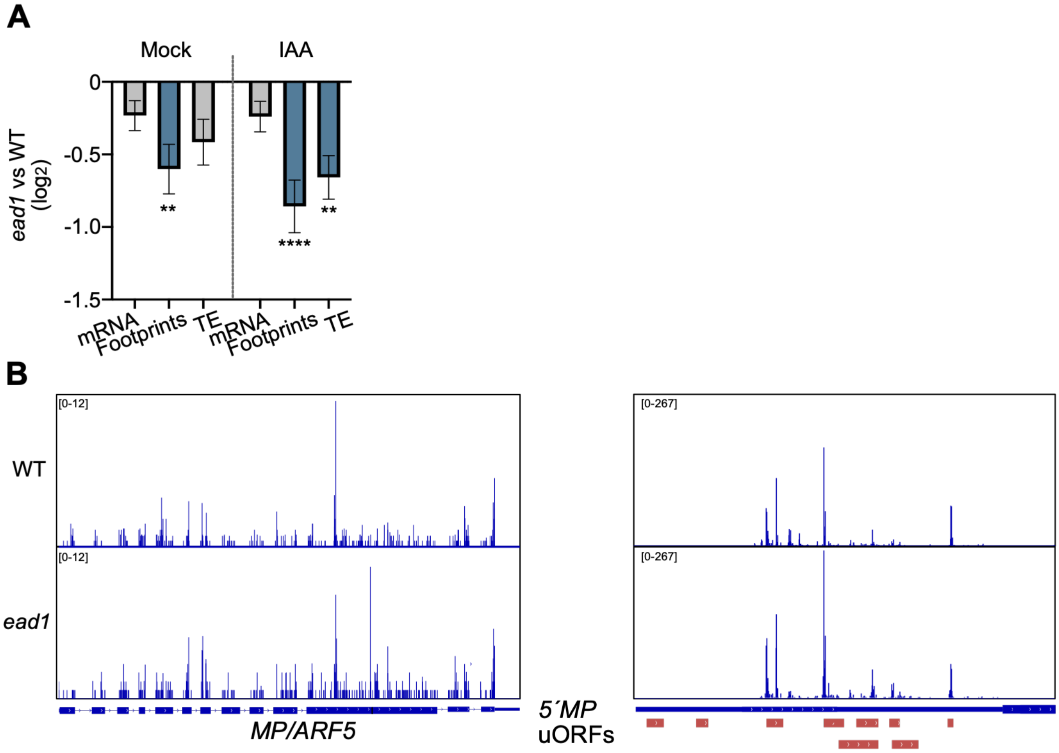
